# FRET-Based Nano-Thermometry Quantifies Laser-Induced Heating in Nanophotonic Structures

**DOI:** 10.64898/2026.12.22.776107

**Authors:** Srijayee Ghosh, Fabian Zundel, Chenyu Wen, Alexander Vogel, Xiliang Yang, Benjamin Vermeer, Sabina Caneva, Sonja Schmid

## Abstract

Nanophotonic structures have attracted interest across diverse fields, since their ability to confine light enables a wide range of applications. However, measuring the extent of laser-induced heating in such devices – while crucial in biological and other contexts – has remained challenging owing to methodological limitations in nanoscopic thermometry. Here, we introduce a simple and robust method to measure local temperatures inside nanophotonic structures. We focus on nano-wells in metal films on glass, used as zero-mode waveguides (ZMWs) in biophysics, to suppress background fluorescence in concentrated samples. Using single-molecule FRET, we harness the Arrhenius dependence of biomolecular dynamics measured in situ, to present a calibrated nano-thermometer that converts kinetic rates into absolute temperatures. It provides a local readout that is insensitive to photophysical artefacts, offering 1.8°C precision within few seconds. Using experiments and simulations, we systematically characterize laser-induced heating across different ZMW materials, light polarizations, as well as continuous and pulsed illumination schemes. Our results show that ZMW temperatures can be stably controlled from ambient to physiological temperatures and up to > 70°C, depending on configurations. Moreover, aluminium generates 1/3 less heat than palladium and gold, and p-polarized light causes a >2.5-fold higher temperature increase than s-polarized light. Lastly, pulsed excitation revealed two distinct averaging mechanisms, indicating temperature-equilibration times in the low-millisecond range. Altogether, this work resolves longstanding questions about laser-induced heating in ZMWs and introduces a robust and versatile method for nanoscopic thermometry that is applicable well beyond ZMWs.

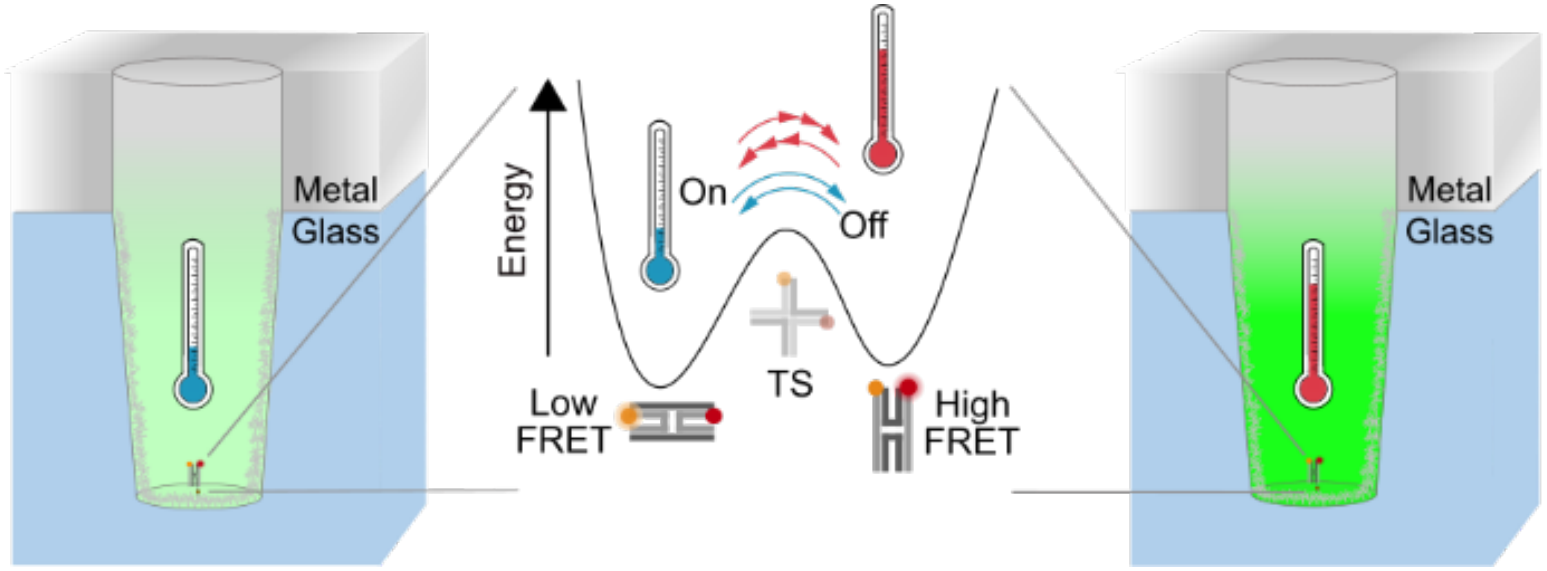

## Introduction

Nanophotonic structures confine, guide, and control light below the diffraction limit, enabling applications ranging from telecommunications and quantum technologies to sensing, imaging, energy harvesting, and consumer electronics. In biophysics, they are increasingly used to create high-intensity optical hotspots, reduce excitation volumes, and/or enhance fluorescence in near-physiological aqueous environments. Numerous applications demonstrate the versatility of nanophotonics in biophysics and biosensing, including plasmonic nanoantennas to enhance fluorescence signals^1^, single-molecule sensing based on single-mode waveguides^2^, nano-apertures serving as zero-mode waveguides (ZMWs)^3, 4^, label-free autofluorescence-based detection of single proteins using ZMW^5^, plasmonic nanorods for label-free molecular sensing^6^, plasmon rulers detecting conformational dynamics of single molecules^7^, optical trapping and manipulation of nanoparticles^8^ and biomolecules^9^, optical detection and controlled analyte translocation through plasmonic nanopores^10, 11^. Commercially used platforms include ZMWs used for single-molecule DNA sequencing and waveguides enabling fluorescence-based protein sequencing^12, 13^.

However, the strong confinement of electro-magnetic fields within nanophotonic structures can lead to localized heat generation, in particular where metallic components are involved. This is important in biological applications, where laser-induced heating may alter biomolecular behavior and kinetic rates, potentially leading to wrong interpretations if neglected. Optical heating in metallic nanostructures results from the partial absorption of incident light, which excites conduction electrons that relax through several pathways, including electron-phonon coupling^14^. This process transfers energy to the metal lattice and generates heat, while resonant excitation of surface plasmons can further contribute to photothermal conversion^15^. The heat then dissipates to the surrounding medium, often comprising an aqueous solution and a glass substrate in the biophysics context. Such heat generation is well documented for various experimental implementations, including gold nanoparticles^16^ and nanorods^17^ ^18^, metal nanowires^19^, plasmonic nanopores^10^, double nano-holes used for optical trapping^20^, and nano-apertures^20^. However, reports about the degree of heating vary and sometimes contradict each other even for similar structures. For example, substantial heating was reported for gold nano-apertures and double nano-holes (> 10°C)^20^, whereas modest temperature increases (< 5°C) were reported for similar structures in plasmonic nanopores^10^, and heating was deemed negligible in palladium nano-apertures used as zero-mode waveguides^21^. These discrepancies highlight the need for a better quantitative characterization of the temperature experienced by target molecules within nanophotonic structures, but most techniques lack the spatial resolution required for quantitative temperature measurements at the nanoscale.

Here, we present a robust method for nanoscopic thermometry and use it to monitor optical heat generation in ZMWs under varied configurations. ZMWs consist of sub-wavelength apertures (here 100 nm diameter, *d*) in a metal film, often deposited on a glass substrate. Since they block the propagation of light above the cutoff wavelength (*λ*_c_ = 1.7*d*)^12, 22^, they provide small excitation volumes in the zeptoliter-to-attoliter range^23, 24^, which enables the resolution of single fluorophores in micromolar concentrations^25^ that are relevant for biochemical processes. ZMWs, originally developed for DNA sequencing^12^, have recently regained popularity because they suppress background fluorescence and locally enhance fluorescence intensities, facilitating a range of studies including live cell imaging^22, 26, 27^, single-molecule Förster resonance energy transfer (smFRET)^28, 29^, optical nanopores^21^, electrochemistry^30^, among others. Optical heat generation in ZMWs was previously investigated via temperature dependent changes in fluorescence intensity, fluorescence correlation spectroscopy, and fluorescence lifetime measurements^20^. However, in ZMWs, these photophysical parameters are confounded by metal-induced fluorescence enhancement and quenching effects^3, 31^, hindering independent temperature measurements whereas methods circumventing those have a low effective time resolution (minutes)^18^.

To overcome such confounding effects, we developed an orthogonal, kinetic approach to quantify optical heat generation inside ZMWs with an effective time resolution of a few seconds. We present a “nano-thermometer” based on the Arrhenius temperature dependence of biomolecular conformational kinetics. Using the well characterized DNA Holliday junction as a sensor molecule, we first calibrate the relationship between conformational kinetics and externally controlled temperature in the absence of ZMWs. We then apply this calibration to determine the local temperature at the very position of surface-tethered molecules inside ZMWs. The result is a reference plot relating laser power to ZMW temperature, with uncertainty measures obtained from cross-validation against independent data. We quantitatively measure ZMW heating across experimentally relevant conditions and compare measurements with finite-element simulations. Specifically, we fabricated ZMWs with three commonly used metals (Pd, Al, Au) and assessed heat generation in relation to their material properties. We find drastic effects under distinct light polarizations and evaluated the response to controlled temperature jumps. Lastly, using pulsed laser excitation and considering two distinct limit cases for temperature equilibration, we estimate the temperature equilibration rate in the combined metal-glass-water environment. Altogether, this work establishes a quantitative reference for temperatures in ZMWs under a broad range of experimental configurations. In a broader sense, our results demonstrate that – beyond achieving single molecule-resolution at physiological concentrations – ZMWs also allow to generate constant physiological temperatures for the study of biomolecular systems from mesophilic and even thermophilic organisms.

## Results and Discussion

Arrhenius kinetics describe the temperature dependence of remarkably widespread kinetic phenomena, ranging from chemical reactions and diffusion across energy barriers, to biological processes, such as cricket chirping and firefly flashing^32^. Building on this robust formalism, we developed a nanothermometer that fulfils the following objectives: (i) it measures temperature within ZMW nano-structures; (ii) it achieves nanoscale spatial resolution; (iii) it reports quantitative temperatures and uncertainties; (iv) it employs a robust readout, namely Arrhenius kinetics that are unaffected by metal-induced photo-physics and other optical artefacts. As a sensor molecule for this nano-thermometer, we chose the well-known Holliday junction (HJ)^33^, whose nanoscale conformational changes follow Arrhenius kinetics that are readily detectable by smFRET (**Figure 1**). In short, these DNA four-way junctions are labelled with a FRET donor and acceptor fluorophore at two arms (see Methods), and in thermal equilibrium, they spontaneously alternate between two conformations with distinct inter-fluorophore distances (ca. 5 vs. 8 nm).

**Figure 1:**
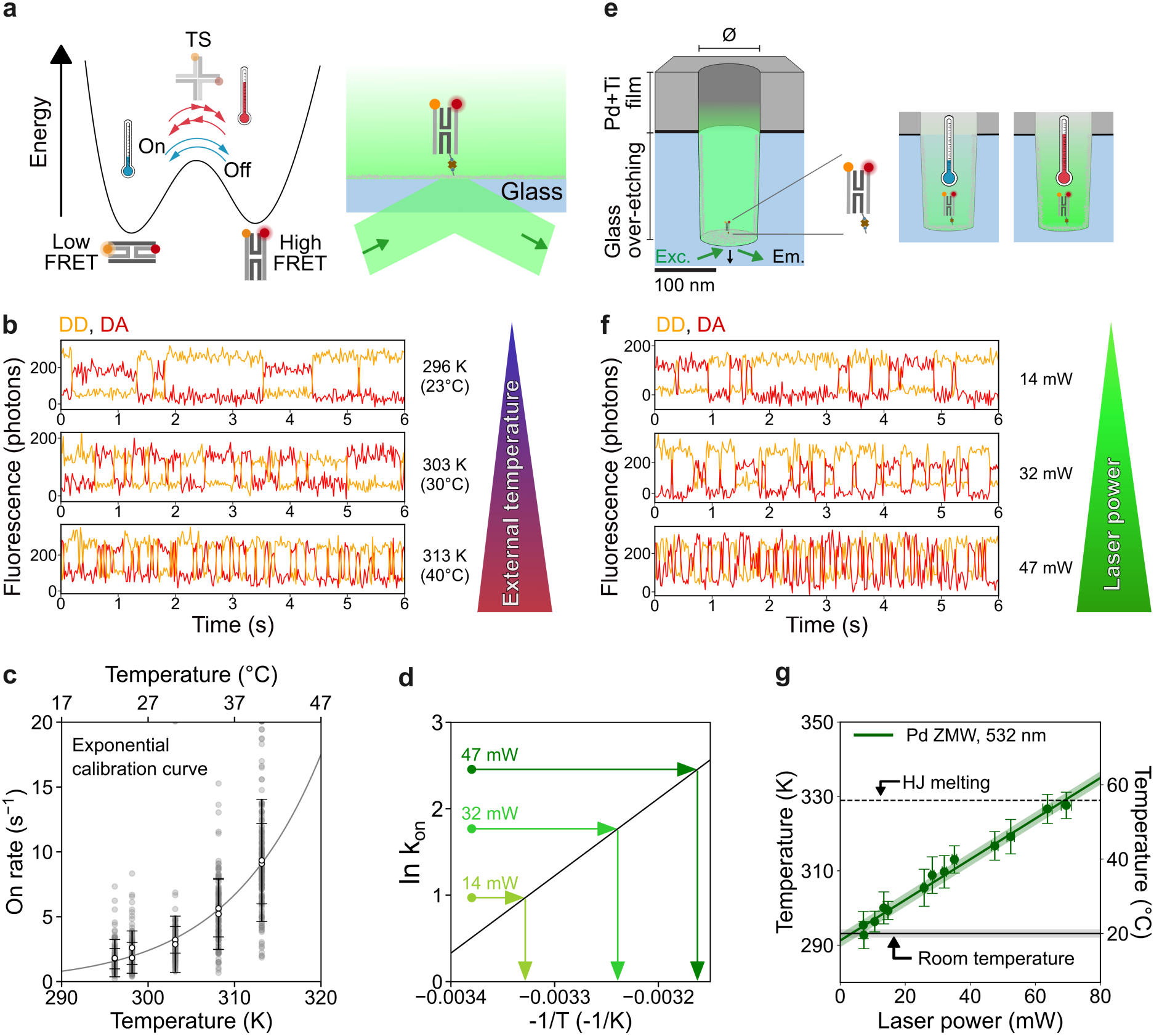
A robust, Arrhenius-based nano-thermometer converting kinetics into local temperatures in nanophotonic structures. **(a)** Schematic energy landscape of a DNA Holliday junction (HJ) which dynamically alternates between two conformational isomers via a transition state (TS) with temperature-dependent slow or fast kinetic rates, as indicated. These Arrhenius kinetics can be measured by single-molecule FRET, for which the HJ is coupled with two fluorophores (donor: orange, acceptor: red) and surface-tethered to conventional (unstructured) glass slides for calibration with external temperature control. **(b)** Single-molecule FRET trajectories show faster HJ interconversion dynamics with increasing temperature, as indicated. Acronyms: DD, donor emission after donor excitation; DA, FRET sensitized acceptor emission after donor excitation. Time resolution: 20 ms. **(c)** Calibration curve of the rate constant vs temperature for the on rates defined in panel (a). (off rates in Fig. S1). Each gray dot shows the rate constant extracted from a single molecule. White dots specify the ensemble average of one experiment. y-error bars represent the standard deviation of the ensemble. The black line is a fit of the Arrhenius equation to the ensemble averages. Total number of molecules: 740. **(d)** Linearized calibration plot for the rate-to-temperature conversion, exemplified for three rate-temperature pairs. **(e)** Schematic cross-section view of a palladium (Pd) zero-mode waveguide (ZMW). A HJ molecule is surface-tethered to the passivated glass via standard biotin-neutravidin binding. Two not-to-scale cartoons illustrate low (high) temperatures at low (high) laser powers, respectively. **(f)** Resulting single-molecule FRET trajectories show faster dynamics with increasing laser power. Acronyms and time resolution as in (b). **(g)** Reference plot of laser-induced temperatures in Pd ZMWs: local temperatures increase linearly as a function of laser power, here 532 nm. Green dots and y-error bars indicate the Gaussian mean and half-width at half-maximum values (HWHM) obtained from fitting the temperature histograms as explained in Fig. S5 (total number of molecules: 483). The x-error bars show the standard deviation of laser power measurements explained in the Methods. The dark green line is a linear fit to the data with a green shaded confidence interval obtained from cross-validation against independent data (see text and Fig S7). The room temperature was 293 ± 1 K. Linearly s-polarized laser excitation was used throughout this figure. 50 mW correspond to 4.3 µW/µm^2^.

### Calibrating Arrhenius kinetics as a temperature readout

First, we measured the conformational kinetics of HJ molecules in the absence of nanophotonic structures, on passivated glass coverslips by total internal reflection (TIR) fluorescence microscopy, to calibrate their Arrhenius kinetics using external temperature control (**Figure 1a**, see Methods). The temperature dependence of the conformational changes is evident from the smFRET trajectories in **Figure 1b**, where each anti-correlated transition of donor and acceptor emission represents an energy barrier crossing between the equilibrium conformations of a single HJ molecule. As expected, faster kinetics are observed at increasing temperatures. To calibrate this temperature dependence quantitatively, we extracted the kinetic rates using SMACKS-based Hidden Markov modelling^34^ (Methods) and found the expected exponential Arrhenius relationship between transition rate and temperature (**Figure 1c**). Fitting the resulting Arrhenius plot in linearized form (**Figure 1d, Figure S1**) provides the activation energies E_a_^on^ = 74.3 ± 4.1 kJmol^-1^ and E_a_^off^ = 76.4 ± 2.5 kJmol^-1^ for forward and reverse transitions, respectively, consistent with literature values of HJ activation energies^35, 36^. Moreover, the Arrhenius plot, obtained from 740 molecules, provides a calibration for converting kinetic rates into temperatures, as indicated in **Figure 1d**, which forms the basis of the nano-thermometer applied to ZMW nanostructures below.

### Local resolution of laser-induced heating in zero-mode waveguides

Next, we repeated the smFRET experiment using ZMWs, to measure the conformational kinetics of HJ molecules that are surface-tethered inside the passivated ZMW nano-well (**Figure 1e**, Methods). We first focus on palladium ZMWs^25^, excited at the same TIR angle as above. Here, the smFRET trajectories show greatly accelerated HJ dynamics with increasing laser power (**Figure 1f**), while the FRET efficiencies are consistent with those measured on regular coverslips (**Figure S2**), and no laser-induced heating is observed on coverslips (**Figure S3**). Comparing the raw data in **Figure 1b,f**, it is thus evident that laser-induced heating in the ZMW generates temperatures significantly beyond room temperature. This kinetic signature of laser-induced heating is highly reproducible and, importantly, the dynamics of the HJ molecule do not change because of potential photo-physical and metal-induced effects on the fluorescence or FRET efficiency signals^37^. The orthogonality of the Arrhenius kinetics from photo-physics makes this temperature readout immune against potential confounding effects in fluorescence lifetime-, brightness-, or auto-correlation-based temperature estimations^20^. In addition, the measurements occur locally at the relevant position of the molecule of interest inside the ZMW. Naturally, the precise position of a given molecule inside the well is unknown, which could potentially lead to varied temperatures experienced by the molecule and thus varied kinetic rates measured. However, the rate distributions obtained for ZMW measurements are not broader than the ones found with coverslips (**Figure S4**). This finding indicates that temperature gradients across the nano-well are small and undetectable with the 1.8 °C resolution limit of our readout (see below). Nevertheless, to average any spatial variances out, we proceed with an ensemble-averaged rate-to-temperature conversion. Briefly, the two kinetic rates per molecule (on and off rate) were individually extracted from an average of forty molecules per condition and converted to temperature values using the calibration curve (n = 2*40 = 80 on average, **Figure S1c,d**). All these temperature values were then combined in one temperature histogram, whose gaussian fit provided the mean temperature and uncertainty for a given condition (detailed in **Figure S5**).

**Figure 1g** shows the resulting reference plot for laser-induced temperatures measured inside palladium ZMWs as a function of laser power, resulting from > 480 molecules. Remarkably, laser-induced heating generated a large range of temperatures spanning from 20°C to 56°C and higher. The upper limit of our readout is set by the melting temperature of the Holliday junction’s duplex DNA, as independently confirmed (**Figure S6**). Practically, the applicable temperature range can be extended using HJ constructs with longer DNA arms to increase the melting temperature if needed. The confidence interval of the combined linear temperature dependence was obtained from cross-validation against independent test data detailed in **Figure S7**. Briefly, a first dataset of smFRET-resolved HJ dynamics measured on externally temperature-controlled coverslips was used for calibration. A separate second dataset was measured consistently and subjected to the rate-to-temperature conversion using the calibration obtained with the first dataset. The inferred temperatures were compared and the maximum root-mean-square orthogonal distance (RMSOD), rounded up to 1.8 °C, was determined as a conservative uncertainty estimate defining the global temperature resolution. Notably, measurement values obtained one year apart remained consistent with each other, reflecting the reproducibility of our nano-thermometry method, whose temperature resolution is consistent with literature values^18^. Altogether, the temperature reference plot in **Figure 1g** shows the expected linear dependence across decades of degree Celsius, including a well-grounded confidence interval. In comparison with previous nano-thermometry approaches^18, 20^, our FRET-based method offers several advantages and internal controls, such as the aforementioned immunity against photo-physical artifacts, two rate values per molecule (on and off rate), spatial resolution provided by the individual molecules, confirmation of functional, non-photo-damaged sensor molecules provided by the observation of conformational dynamics, and faster time resolution of the temperature readout, as discussed further below.

### Comparison to simulations

To gain a better understanding of the nanoscale mechanism of heat generation, we turned to finite-elements simulations of the ZMWs within a three-dimensional periodic domain, matching experimental dimensions (see Methods, **Figure S8a**). In the z-direction, the actual glass and water layers are too thick to compute. We therefore simulated only the region near the metal layer (0.3 µm of glass and 1 µm of water). For temperature comparisons, we then fixed the temperature at the top surface of the water as a boundary condition and temperature reference point. While this approach underestimates the absolute temperature increase, the relative values, qualitative trends, and distributions remain reliable. We first examined how the excitation light distributes in the Pd ZMW structure. **Figure S8b** shows the spatial distribution of the electric field for the inclined excitation used in the experiment. As expected, the electric field is blocked by the metal layer and mainly distributed in the glass below it, where it reaches the water as an exponentially decaying evanescent wave in the nano-well. From the *x*-*y* plane views in **Figure S8b**, we can clearly see that in the glass nano-wells, the electric field is much higher than at the metal surface. In addition, intensity hotspots appear at the circular aperture edges, which we attribute to the plasmonic resonance of the metal. The distribution also shows the benefit of over-milling the ZMW nanoapertures into the glass: the maximal electric field for fluorophore excitation is reached more than 100 nm away from the metal (**Figure 8b**, x-z and y-z views). Because the heat generated in metallic nanostructures is proportional to the electric field intensity (magnitude squared)^38^, the intensity distribution determines the temperature increase. **Figure S8c,d** show the exponential intensity decay and the resulting temperature distribution along the central axis through a ZMW for varied excitation wavelengths. Longer wavelengths result in a lower temperature increase. This trend reflects the wavelength-dependent light absorption properties of the materials involved (i.e., their dielectric properties). Taken together, the simulations link the intensity distribution to the local temperature increase and show how material properties and excitation wavelength govern laser-induced heating. They thus provide a mechanistic basis for interpreting the trends across experimental conditions in the following sections.

### Metal dependence of laser-induced heating in ZMWs

We next use the nano-thermometry approach to compare laser-induced heating in ZMWs of three commonly used metals, viz. palladium (Pd)^21, 22^, gold (Au)^30, 39, 40^ and aluminium (Al)^29, 39, 41–43^, that have been used for applications in live cell imaging^22^, studying enzyme kinetics^30^ and DNA sequencing^43^, respectively. Building on our recent DyeCycling work^25^, we fabricated all three ZMW types with identical pre-validated geometries (100 nm thick metal, 100 nm diameter, 175 nm over-milling into the glass; see Methods), and verified their quality using scanning electron microscopy (**Figure 2a-c**). Top-view images show the circular ZMWs separated by 1 µm, whereas cross-sectional images reveal their slightly conical shape. Applying the nano-thermometer to all three conditions provides corresponding temperature reference plots compared in **Figure 2d-f**. Normalized by the laser power density (see Methods), we find that palladium (5.8±0.3 °C /µW/µm^2^) and gold (6.1±0.4 °C / µW/µm^2^) generate 1.5 times higher absolute temperature increases than aluminium (3.9±0.3 °C / µW/µm^2^), as expected from the significantly higher reflectivity of Al^44^. smFRET traces measured in all three ZMW types directly show this qualitative (**Figure 2g**), with slower HJ dynamics observed in Al ZMWs under identical measurement conditions. While the brightness of individual molecules always varies, the mean fluorescence intensities were consistent across the three metals. This contrasts with earlier reports of material-dependent fluorescence intensities^45^, which we attribute to our over-milled geometry, designed to increase the average molecule-to-metal separation and thereby reduce metal-induced artifacts in FRET efficiency measurements.

**Figure 2:**
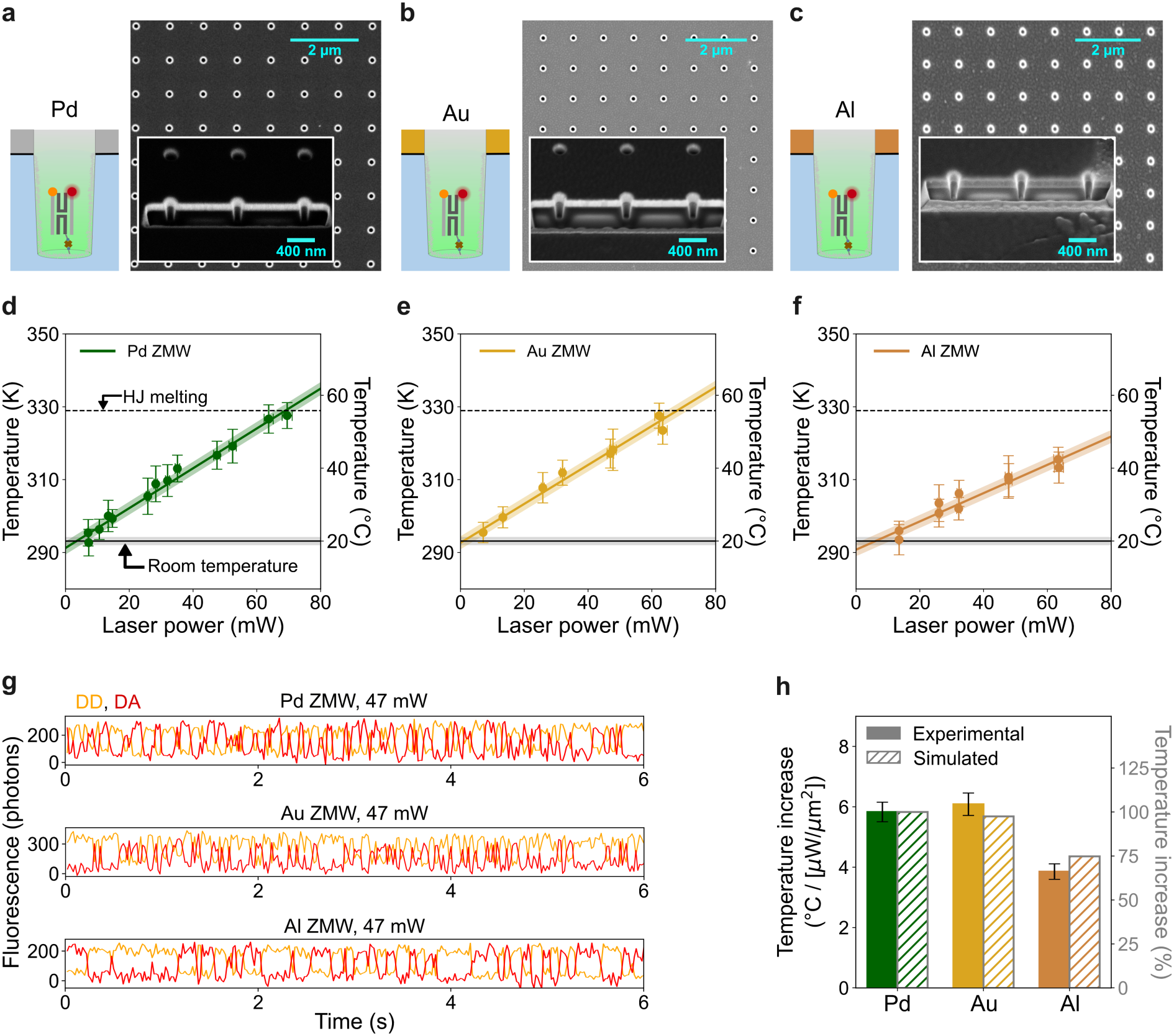
Metal dependence of laser-induced heating in ZMWs. **(a-c)** Scanning electron microscope (SEM) images of ZMWs made from palladium (Pd), gold (Au) and aluminium (Al). Insets show cross-section views of three apertures. **(d-f)** ZMW temperature as a function of 532 nm laser power for ZMW made from Pd (green), Au (gold), and Al (brown), respectively. Consistent with their material properties, Pd and Au cause similar laser-induced heating and Al causes lower heating. Solid green, yellow, brown dots and y-error bars indicate centers of Gaussian fits to the measured temperature distributions and their corresponding uncertainties, explained in Fig. S7. The x-error bars show the standard deviation of laser power measurements explained in the Methods. The shaded confidence intervals represent the global uncertainty from cross-validation against independent data (Fig S7). Total number of molecules: 483 (Pd), 369 (Au), 265 (Al). **(g)** Representative smFRET trajectories showing HJ dynamics recorded in Pd, Au, and Al ZMWs at constant laser power (47 mW) show slower dynamics in the Al ZMW indicating lower temperatures. Acronyms: DD, donor emission after donor excitation; DA, FRET sensitized acceptor emission after donor excitation. Time resolution: 20 ms. **(h)** Comparison of the temperature increase measured in Pd, Au, and Al ZMW with simulations. The experimental absolute temperature increase (in °C/[µW/µm^2^]) with uncertainties obtained by bootstrapping (see Methods), is compared to corresponding simulated values obtained at the bottom of the nano-well (see Figure S9e). Since the simulations cannot provide absolute temperatures, the relative values were normalized to the experimental Pd value. Linearly s-polarized laser excitation was used throughout this figure. 50 mW correspond to 4.3 µW/µm^2^ in the experiment.

**Figure 2h** compares the experimentally measured temperature increase to simulation results obtained for the nano-well bottom of the three ZMW types (cf. **Figure S9**). The simulations incorporate the experimental geometry and the optothermally relevant material properties (**Table 2**), including the 5 nm titanium adhesion layer, which was found to contribute to laser-induced heating^46, 47^. Taken together, experiment and simulation show good agreement, with Al ZMWs exhibiting 1/3 less heating than Pd and Au ZMWs. This consistency further validates the nanothermometry approach and establishes heat generation as a key factor to consider when choosing the ZMW metal and design, alongside the metal’s chemical stability, optical compatibility, and ease of fabrication^21^. For Al, these considerations include its susceptibility to corrosion in salt-containing buffers, complications in fabrication associated with its native oxide layer, and higher laser powers required to achieve physiological temperatures in the ZMW.

### Light polarization dependence of ZMW heating

The polarization of the excitation light has a pronounced effect on the laser-induced heating in ZMWs. The inclined TIR-excitation used herein results in distinct s- and p-polarized configurations for linearly polarized light (**Figure 3a**)^48^. Under s-polarization, the electric field component of the electro-magnetic wave is normal (perpendicular) to the plane of incidence, while in p-polarization, it is parallel. So far, we considered s-polarized light as the standard configuration in this work. Now, for Pd ZMWs, we compare it to the p-polarized configuration, experimentally realized using a λ-half waveplate. **Figure 3b** shows representative smFRET trajectories of HJ dynamics under either configuration. It is evident that p-polarization leads to faster HJ dynamics than s-polarization, indicating increased heat generation under p-polarization as systematically established in **Figure 3c**. Interestingly, the photon counts are lower on average under p-polarization (**Figure 3b, Figure S11**). This suggests that the HJ molecules sit mainly at the bottom of the nano-well, where the simulations show a weaker electric field than under s-polarization (**Figure S10**). The lower brightness, together with the faster dynamics under p-polarized excitation, limits the accessible laser power range in our experiments because of the following trade-off. Higher laser power increases the photon rate but also generates more heat which accelerates the dynamics. Resolving these faster dynamics requires shorter exposure times, which cancels the signal-to-noise benefit of the higher photon rate. Consequently, **Figure 3c** shows p-polarization data only for low laser powers (≤ 20 mW) and grayed out datapoints indicate the resolution limit of our analysis (i.e. FRET histograms lacking two distinct populations, see **Figure S12**). Nevertheless, the data suggest a > 2.5-fold increase in laser heating for p- relative to s-polarization, consistent with the simulations (**Figure 3d**), whereas control experiments on coverslips without ZMW show no difference between s- and p-polarized excitation (**Fig. S13**).

**Figure 3:**
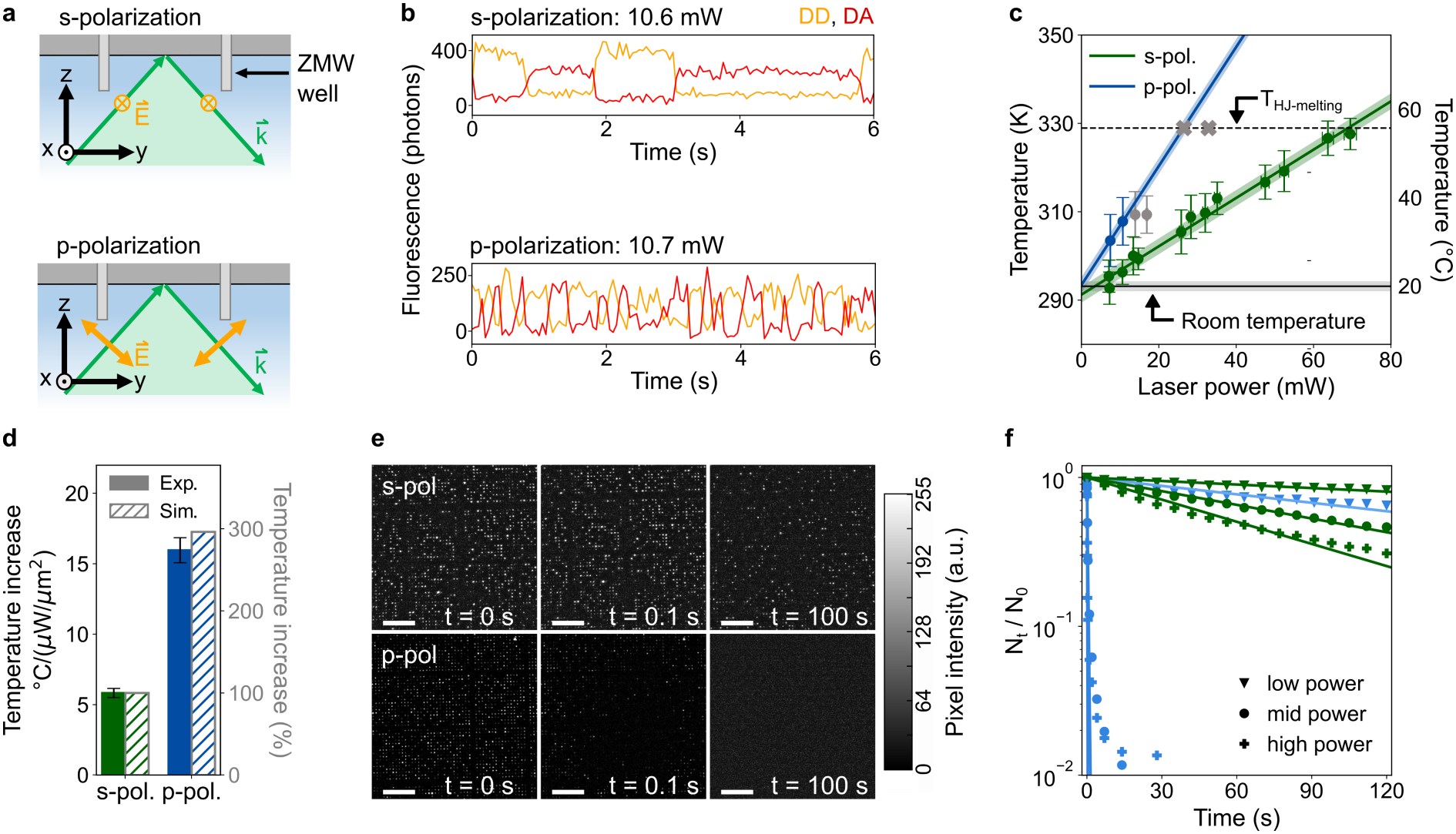
Effect of light polarization on laser-induced heating in ZMWs. **(a)** Schematic illustration of the glass metal interface in ZMWs under s- and p-polarized excitation. Green arrows represent the wave vector 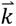 (propagation direction), whose reflection at the metal defines a plane (light green). By convention, in s-polarization (top), the electric field component 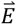 (orange) of the electromagnetic wave is normal to this plane, whereas in p-polarization (bottom), it is parallel to the plane. **(b)** Representative smFRET trajectories show slower HJ dynamics under s- compared to p-polarized excitation. Donor emission after donor excitation (orange); FRET sensitized acceptor emission after donor excitation (red). Time resolution: 50 ms; laser power: 10.6 mW, 10.7 mW (s-, p-polarization). **(c)** ZMW temperature in Pd-ZMW as a function of 532 nm laser power for s-polarization (green) and p-polarization (blue). Grayed out datapoints in p-polarization were limited by insufficient signal to noise ratio and time averaging (see Figure S12) and were excluded from the fit. Gray crosses indicate laser powers causing instant DNA melting and signal loss (see f). Compared to s-, p-polarized light causes increased heating. Total number of molecules: 483 (s-polarization), 46 (p-polarization). 50 mW correspond to 4.3 µW/µm^2^ in the experiment. **(d)** Comparison of the temperature increase measured under s- and p-polarized excitation with simulations. The experimental absolute temperature increase (in °C/[µW/µm^2^]) with uncertainties obtained by bootstrapping (see Methods) is compared to corresponding simulated values obtained at the bottom of the nano-well (see Figure S10d). For p-polarization, the relative uncertainty obtained under s-polarization is shown, because bootstrapping is not useful with only two measurable datapoints. Since the simulations cannot provide absolute temperatures, relative values are normalized to the experimental value under s-polarization. **(e)** Camera frames acquired under s- and p-polarization show the successive loss of bright spots representing HJs in ZMW at different time point (scale bars: 10 µm; laser power: 26.0 mW / 26.5 mW for s-/p-polarization, respectively). In p-polarization, the molecules reach only 36% of the fluorescence intensity of s-polarization and the signal decays rapidly compared to s-polarization due to HJ-melting. **(f)** Fractional fluorophore survival numbers N(t)/N_0_ as a function of time (semi-logarithmic plot) under s-polarized excitation (green color code, 532 nm at 13.5 mW, 26.0 mW, 32.2 mW) and p-polarized excitation (blue color code, 532 nm at 13.8 mW, 26.5 mW and 32.9 mW). Fraction decays were fitted with an exponential function to guide the eye. At 26.5 mW and 32.9 mW in p-polarization, the majority of fluorescence signal is lost within a few 100 ms (1350-3000 molecules per plot).

The strongly increased temperature under p-polarization was further confirmed by fluorophore survival statistics indicating DNA melting (**Figure 3e, f**). **Figure 3e** compares camera frames acquired under s- and p-polarization (26 mW vs. 26.5 mW, respectively). Under s-polarization, the fluorescence signals of HJ molecules decay slowly in the ZMWs, over > 100 s, mainly due to photobleaching at a measured temperature of 37°C. In contrast, under p-polarization, the majority of fluorophores disappear almost instantly within 0.1 s, although lower fluorescence intensities commonly correlate with slower bleaching. **Figure 3f** quantifies the fluorophore survival statistics for several laser powers. Under s-polarization, the fluorophore counts (green data) decay slowly, and the decay rate increases with laser power as expected for photobleaching. Under p-polarization, the behavior is similar at low laser power of 13.8 mW. At 26.5 mW, however, 50% of the signal is lost after only 200 ms, and at 32.9 mW after only 60 ms (cf. grey crosses in **Figure 3c**). Photobleaching alone cannot explain this abrupt, biphasic behavior, but DNA melting can: the extrapolated temperatures in **Figure 3c** reach the HJ melting temperature (56°C, separately determined in **Figure S6**) at 26.5 mW and exceed it at 32.9 mW.

According to electromagnetic theory, only normal electric field components can exist at an ideal metal surface. Because there is no normal electric field component for s-polarized light, the simulations show near-zero electric field at the metal-glass interface (**Figure S10a**). Conversely, p-polarized light contains a normal electric field component causing a much higher electric field intensity at the glass-metal interface and inside the metal aperture (**Figure S10b**). These differences in light-matter interaction give rise to distinct reflectivity and absorptivity under s- and p-polarization, as described by the Fresnel equations^48^. P-polarized light is reflected less efficiently, exhibiting a reflectivity minimum of 40.2% at 69.2° for Pd near the TIR angle, while s-polarized light is 84.1% reflected at the same angle. Therefore, due to differences in their interaction with surface electrons in the metal^49^, more light is absorbed and consequently more heat generated under p- vs. s-polarization. Additionally, surface plasmons contribute differently to heating under p- and s-polarization, because they are excited only by electric field components normal to the metal surface. Consequently, for a perfectly flat metal surface, only p-polarized light can excite surface plasmons, whereas weak excitation is possible for s-polarized light due to surfaces roughness or non-periodicities like ZMWs^20, 49, 50^. Altogether, polarization-dependent differences in light-matter interactions explain the significantly increased heat generation of ZMWs under p-polarized compared to s-polarized light, as found consistently by experiments and simulations.

### Time dependence of laser-induced heating

Next, we performed temperature jump experiments and pulsed excitation of Pd ZMW to validate the time resolution of the nano-thermometer and assess the timescales of heating and dissipation. First, using continuous wave (cw) excitation at 532 nm, we investigated the effect of temperature jumps executed by switching from 26 mW to 47 mW laser power or vice versa as illustrated in **Figure 4a**. As expected within the timescales of our readout, we find an instant response of the HJ dynamics measured by smFRET, i.e. instantly faster or slower kinetics (**Figure 4b**). Note that, despite the 50 Hz sampling of the smFRET measurement, the effective time resolution of the kinetics-based temperature readout is ∼2 s, limited by acquiring sufficient conformational transitions. Hence, the faster the dynamics the faster the temperature readout, since more conformational state transitions make the rate estimation more accurate (**Figure S14**). The time resolution is thus much slower than laser-induced heating and dissipation in metals (picoseconds and nanoseconds, respectively)^14, 51^, or heat dissipation into aqueous solution (milliseconds for micrometer distances)^52^. Consequently, we find instant and fully reversible heating to 46°C and cooling to 37°C (**Figure 4b**) with our Arrhenius-based nano-thermometry approach.

**Figure 4:**
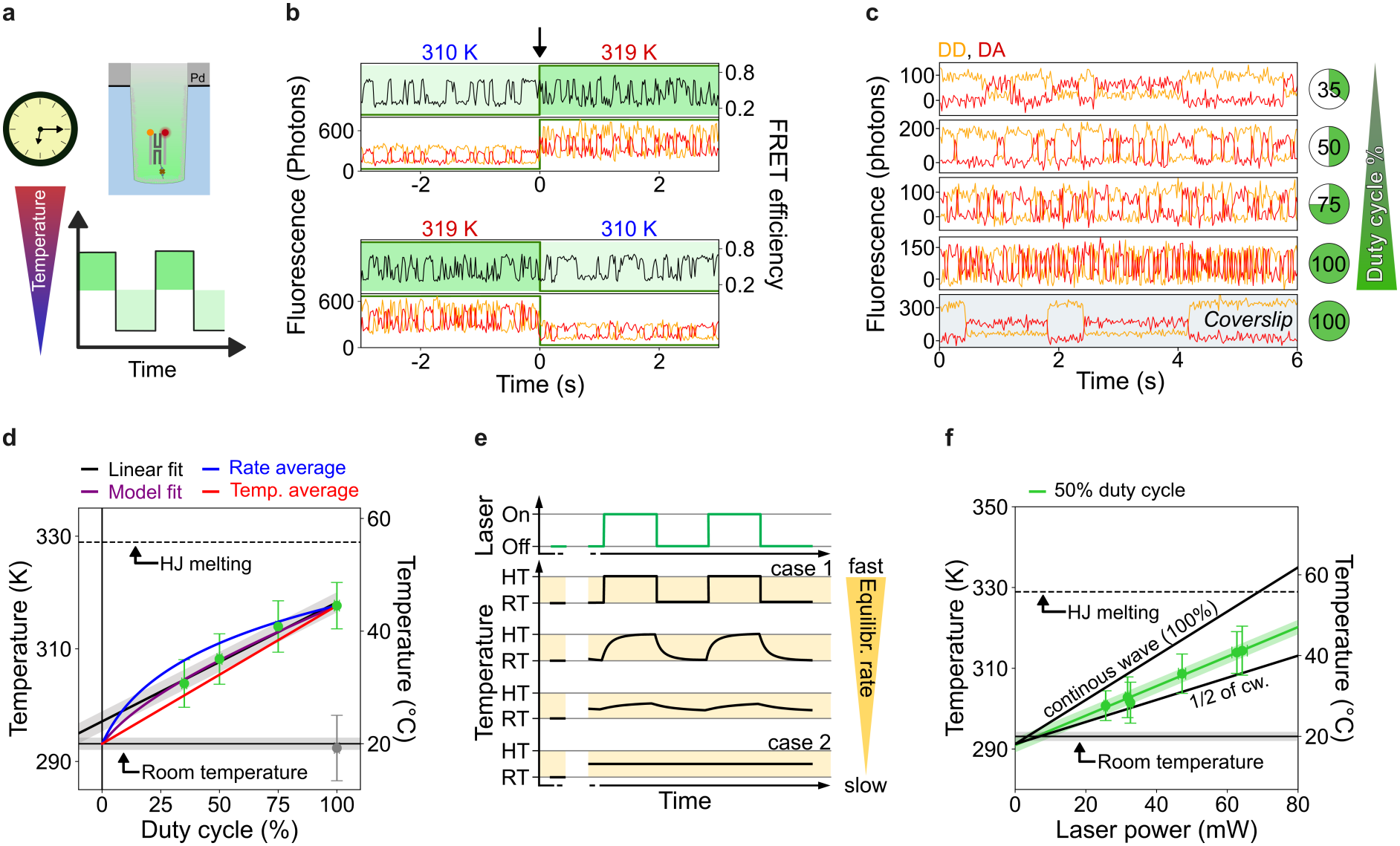
Time-dependence of laser-induced ZMW heating. **(a)** Schematic illustration of temperature jump experiments. **(b)** Representative smFRET trajectories of temperature jump experiments in Pd ZMW: HJ dynamics immediately and visibly change at the indicated laser power change (light green: 26 mW, dark green: 47 mW). Identical temperatures (37°C and 46°C) were obtained for jumps from low to high temperature and vice versa. The first 2 s after changing the laser power were sufficient for analysis. Total number of molecules: 78. **(c)** smFRET trajectories measured in Pd ZMW with pulsed excitation and varied duty cycles, specified on the right as percent of laser on-time within a 20 ms cycle time. Increasingly fast HJ dynamics indicate corresponding ZMW heating. Constant laser power (47 mW) and camera exposure time (17 ms) were used in all four cases. Negative control: On a coverslip, no heating beyond room temperature (20°C) is observed under the same conditions. **(d)** Experiment derived temperatures (green) as a function of laser duty cycle with error bars indicating uncertainties HWHM as specified in Fig S5. The linear fit to the data (black) follows the trend but does not converge to room temperature at 0% with the global confidence interval included in gray. The temperature-averaged limit case 2 (red) for slow equilibration (fast pulses) follows a linear dependence. The rate-averaged limit case 1 (blue) for fast equilibration (slow pulses) follows a non-linear dependence. Only a model combining both limit cases (purple) fits the experimental data well and converges to room temperature at 0%. No heating is observed in coverslip-based control experiments (gray datapoint). Total number of molecules: 752 (duty cycle), 27 (coverslip). **(e)** Schematic showing temperature trajectories for different temperature equilibration rates after a long repetition of identical laser pulses. Limiting case 1 with fast equilibration leads to a temperature profile consistent with the laser profile. Limiting case 2 shows slow equilibration rates leading to an average temperature. At an intermediate equilibration rate, the resulting temperature profile becomes a mix of both limit cases. **(f)** ZMW temperature in Pd-ZMW as a function of laser power for 100% duty cycle (black) for 50% duty cycle (light green). With 50% duty cycle, more than half of the temperature increase is measured. Time resolution 100% duty cycle (10-50 ms), 50% duty cycle (20 ms). Total number of molecules: 483 (100% duty cycle), 361 (50% duty cycle).

To still probe faster timescales in the low millisecond range, we turned to pulsed laser excitation and varied the 50 Hz duty cycle from 35% laser on time to 100% on time, i.e. continuous wave (cw) excitation. The smFRET trajectories in **Figure 4c** show the expected acceleration of HJ kinetics across this range, indicating corresponding heating. As a negative control, no acceleration is observed on coverslips without ZMW, both qualitatively (**Figure 4c** bottom) and quantitatively (**Figure 4d**). Also, shifting a 7 ms detection interval from the beginning to the end of a 17 ms excitation interval had no measurable effect (**Figure S15**). Interestingly, while the kinetics-derived temperatures increase with increasing laser on time, a free linear fit does not converge to room temperature at 0% on time (gray line in **Figure 4d**). Note that duty cycles < 35 % are experimentally inaccessible due to insufficient fluorescence emission. Upon closer inspection, this deviation from the expected linearity provides information about fast temperature equilibration times if two limit cases are considered.

Limit case 1, illustrated in **Figure 4e** (top), assumes fast temperature equilibration of the nanoscale environment composed of metal, glass and aqueous solution, occurring within microseconds or faster (i.e. < 1ms). In this case, the local ZMW temperature closely follows the laser on/off cycles, and HJ molecules are exposed to repeated temperature jumps between room temperature during laser-off intervals and 45°C during laser-on intervals (i.e. the temperature under cw excitation). The resulting smFRET-derived kinetic rates are thus averages of the corresponding slow and fast HJ interconversion rates, weighted by the duty cycle. In **Figure 4d**, this rate-averaged scenario 1 (blue line) would result in a logarithmic temperature dependence, which overestimates the measured temperatures (green). By contrast, limit case 2 (**Figure 4e**, bottom) assumes very slow temperature equilibration over ≥20 ms (the inverse pulse rate). Under this assumption, the HJ molecule experiences an averaged intermediate temperature between room temperature and 45°C (corresponding to 0% and 100% duty cycle, respectively), weighted by the duty cycle. This temperature-averaged scenario 2 would result in a linear temperature dependence (red in **Figure 4d**), which underestimates the measured temperatures (green).

The measured temperatures thus lie between the limit cases of fast and slow temperature equilibration, suggesting an intermediate equilibration rate, leading to the mixed scenario illustrated in **Figure 4e** (center). Indeed, combining both limit cases in a weighted fit to the data (purple line in **Figure 4d**) yielded weights of 45% for the rate-averaged limit case 1 (fast equilibration) and 55% for the temperature-averaged limit case 2 (slow equilibration). The validity of this finding is further corroborated by **Figure 4f**, where the duty cycle is kept constant at 50% (light green data) while varying the laser power. Consistent with **Figure 4d**, a duty cycle of 50% leads to temperatures > 50 % of the continuous 100% case, namely 63% across all laser powers, while still linearly converging to room temperature, as expected. While this overestimation arises from extracting temperatures from kinetic rates that scale exponentially with temperature (i.e. real time-averaged temperatures always follow the red line in **Figure 4d**), this averaging effect reveals helpful information on the timescales of temperature equilibration. The comparison of our data with the two limit cases clearly shows that temperature equilibration occurs on low-millisecond timescales in this ZMW system composed of metal, glass, and aqueous solution – much slower than nanoseconds discussed in other cases. If equilibration were faster, the data would follow the rate-averaged line; if it were slower, the data would follow the temperature-averaged line. This finding results directly from the distinct rate- versus temperature-averaging mechanisms in each limit case, which allowed us to probe timescales orders of magnitude below the time resolution of the HJ kinetic analysis (seconds). Altogether, using cw excitation, we demonstrated reversible laser-induced temperature jump experiments in Pd ZMW; and using pulsed excitation with varied duty cycles, we found that temperature equilibration occurs on low millisecond timescales.

## Conclusion

This work resolves a longstanding question about laser-induced heating inside nanophotonic ZMW structures, composed of nano-apertures in a metal film on glass. Local temperatures inside ZMWs can span from room temperature to over 70°C under relevant measurement conditions, depending on experimental configurations and material properties. Palladium (5.8±0.3 °C / µW/µm^2^) and gold (6.1±0.4 °C / µW/µm^2^) generate 1.5 times higher temperature increases at a given laser power than aluminium (3.9±0.3 °C / µW/µm^2^), consistent with the material properties of the three metals. Under continuous-wave illumination, the local temperature increased linearly with laser power and extrapolated to room temperature at zero laser power, as expected. The polarization of the incident light strongly affected heat generation: p-polarized light generated >2.5 times more heat than s-polarized light under inclined TIR illumination. This difference is consistent with the non-zero electric-field component normal to the metal surface for p-polarized illumination, which can enhance absorption and photothermal conversion, whereas s-polarized illumination lacks such a normal component. Also, epi illumination used in confocal smFRET experiments lacks the normal field component, hence corresponding heating is expected for confocal experiments.

These findings were enabled by a simple and robust nano-thermometry method that we developed to measure local temperatures inside nanophotonic structures. Because the temperature readout is based on the Arrhenius kinetics of biomolecular conformational changes, it is insensitive to photophysical artifacts associated with metal-induced fluorescence quenching or enhancement. The temperature precision is 1.8 °C and the time resolution is below 2 s. This time resolution and the dynamic range can be conveniently adjusted through ionic strength and Holliday junction construct design, respectively. Temperature jump experiments revealed full reversibility of temperature increase and decrease. Experiments with pulsed laser excitation revealed distinct averaging regimes in Arrhenius-based thermometry, viz. a rate-averaged limit at fast and a temperature-averaged limit at slow temperature equilibration. This effect allowed us to estimate the timescale of temperature equilibration to be in the low millisecond range in this metal-glass-water system. No measurable temperature gradients remain after this equilibration time, as indicated by rate distributions consistent with those obtained on coverslips.

Our results have direct implications on experiments using nanophotonic structures, such as ZMW or other nano-apertures in metal films, including double nano-holes, plasmonic tweezers, etc. In a biological context, our results show that physiological temperatures – relevant to mesophilic as well as thermophilic organisms – can be stably achieved and controlled using conventional excitation lasers, without requiring infrared light or other heating equipment. Moreover, the nano-thermometry technique presented here is readily applicable to various systems, such as plasmonic nano-antennas^1^, nanorods^17^, and more. And by extension, our results provide temperature estimates for related systems like plasmonic nanopores. Collectively, we present a robust nano-thermometer and quantitative reference values for the temperatures generated by laser-induced heating inside nanophotonic structures.

## Methods

### DNA Holliday junction preparation

The Holliday junction design and naming conventions were taken from the HJ7 design described previously^33^. See ***Table 1***. The oligonucleotide strands were diluted to 1 μM in TNM-50 buffer (50 mM Tris(hydroxymethyl)aminomethane hydrochloride, 50 mM sodium chloride, 50 mM magnesium chloride, pH 8.0). These were annealed at 90°C for 10 min and cooled from 90°C to 7°C at 1°C/min using a thermocycler (MasterCycler Gradient, Eppendorf, Germany). The junctions were stored at 4°C until use.

**Table 1:**
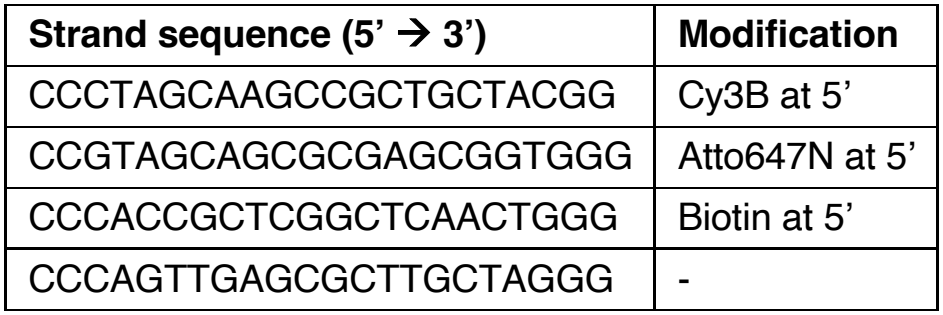
DNA sequences of the Holliday junction. DNA oligonucleotides were purchased from Biomers (Germany) in high-performance liquid chromatography (HPLC)-purified form.

### Zero-mode waveguide fabrication

The ZMWs consist of 100 nm diameter apertures milled into a metal film deposited on a 22 mm × 22 mm high-precision (1.5H) borosilicate coverslip (Paul Marienfeld, Germany). Coverslips were annealed at 500°C for 1 h, incubated in 2% Hellmanex III® for 2 h, washed by ultrapure water, dried under a stream of nitrogen, and treated with oxygen plasma (5 min, 0.2 mbar, 30 W, 0.5 L/h oxygen gas flow using a Plasma Prep III, SPI supplies, USA). After coating with a Ti adhesion layer (5 nm), Pd, Al or Au (95 nm) were deposited via an electron beam evaporator (custom setup with components from Telemark (US), Inficon (CH) and Sharon Vacuum (US). ZMW arrays were fabricated by focused ion-beam (FIB) milling using a Zeiss Crossbeam 540 equipped with a Ga ion source. To obtain holes with 100 nm diameter and over-milling of 175 nm an acceleration voltage of 30 kV and beam current of 50 pA was used. The process was automated using the SmartFIB software, setting a diameter of 65 nm, a pitch of 1 μm and an ion dose of approximately 75, 90 and 150 mC/cm^2^ for Au, Pd and Al coatings, respectively. Cross-sections were cut using a 10 pA ion beam to control the quality of the milling (SEM micrographs in **Figure 2a,b,c**). The chamber pressure during FIB milling process was 9.0 × 10^-8^ mbar.

### Precleaning surfaces and substrates

ZMW and temperature controlled coverslips (TCC) were cleaned before each use with the following protocol, adapted from methods described previously^53^ ^54^. The surface was cleaned with hand-gloved gentle scrubbing using 10% household detergent solution; then washed sequentially using ultrapure water, acetone and ethanol and dried with nitrogen flow. ZMWs and TCC were then treated with oxygen plasma (80 millitor, 100-Watt radiofrequency power) for 5 min followed by sonication in 5% household detergent solution for 20 min (10 min for TCC). Lastly, ZMWs were washed with ultrapure water and sonicated in ultra-pure water (3x 5 min) and acetone (1x 20 min) followed by drying with N_2_ flow (TCC without sonication in acetone). TCC were additionally cleaned by adding 37% HCl to reservoir for 10 min. HCl was removed and TCC substrates were washed with ultra-pure water, sonicated in ultra-pure water (3x 5 min) and ethanol (1x 5 min) followed by drying with N_2_ flow. Standard coverslips, for measurements at room temperature, were heated to 500°C for 1h to remove contaminants.^55^

### Surface passivation

For wetting the ZMW, oxygen plasma treatment was performed before surface functionalization. All substrates were functionalized using Vectabond ® (3-aminopropyltriethoxysilane, Vector Labs, USA). Measurement wells were formed using silicone culture well gaskets (Grace Labs, USA). Passivation of the glass surface (also the bottom of the ZMWs) was done with a mixture of 11.2% (w/v) polyethylene glycol (mPEG-succinimidyl valerate MW 5000, Laysan Bio Inc., USA) and 0.4% (w/v) biotinylated PEG (biotin-PEG-succinimidyl carbonate MW 5000, Laysan Bio Inc., USA) in 10 mM MOPS buffer pH 7.5 and incubated in a humid chamber at 4°C overnight. Then, measurement wells were washed with excess water and dried with nitrogen flow. The functionalized waveguides and glass substrates were stored under nitrogen gas at −20°C until use.

### TIRF microscope

All smFRET recordings were acquired on a custom-built TIRF setup with 532 nm and 637 nm excitation lasers (Coherent, OBIS 532LS 150 mW and Obis 637LX). TIRF excitation and fluorescence detection occurred via a Nikon CFI Apochromat TIRF 100x NA1.49 oil immersion objective incorporated in a Nikon Eclipse Ti2-E microscope body with a horizontal stage (MS-2000, Applied Scientific Imaging, USA). A dichroic mirror (ZT640rdc-UF3, Chroma, VT, USA) separated donor and acceptor emission before bandpass filtering (donor: 550-615 nm using ET585/65m; acceptor: 655-755 nm using ET706/95m, both Chroma, VT, USA) and detection using two Kinetix 22 cameras (s-CMOS, Teledyne Photometrics, AZ, USA). Nikon’s perfect focus system including a 855nm-LED did not affect the temperature measurements, as confirmed twofold: by extrapolation to room temperature at 0 mW laser power and by detecting the HJ melting temperature that was separately verified (see below). Alternating laser excitation (ALEX) controlled through custom LabView scripts (National Instruments, US) was used for acquiring data for the calibration curves. For experiments under p-polarized excitation, a polymer zero-order half-wave plate (532nm, WPH10ME-532, Thorlabs) was placed in the excitation path of the laser, rotating the light by 90°.

### Laser power density measurement

The laser power was measured on top of the objective in epi-configuration using a power meter (Thorlabs PM100D). The illuminated area (1/e^2^) at the focus point was (11.6 ± 0.6) x10^3^ µm^2^ for the 532 nm laser, as obtained by 2D Gaussian fitting of the photobleaching-induced fluorescence intensity reduction of a coverslip densely covered with Cy3b fluorophores (**Figure S16**). The coverslip was prepared by incubation of 17 µM Cy3b in TNM50-200 buffer (50 mM Tris(hydroxymethyl)aminomethane hydrochloride, 50 mM sodium chloride, 200 mM magnesium chloride, pH 8.0), followed by replacement of the fluorophore solution by TNM50-200 buffer.

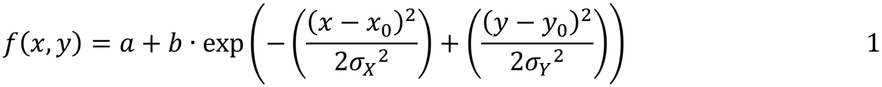

The measurement was done in duplicates with one Gaussian fit per second for 1 min laser exposure at 7.2 mW, yielding twice 59 fitted acquisitions. The illuminated area was then calculated using the mean *σ_X_* and *σ_Y_* plus their standard deviations, considering the camera pixel size of 0.064 x 0.064 µm^2^. For reference, the resulting laser power density at 50 mW is 4.3 ± 0.25 µW/(µm)^2^.

### Single-molecule FRET measurements

The temperature vs dynamics calibration curve was acquired using the VAHEAT temperature control unit (Stable Scopes GmbH, Germany) using their TCC (SmS-R) substrates with incorporated thin film heater and temperature sensor. Measurement wells of TCC, glass coverslips, and ZMW were incubated with 0.25 mg/mL neutravidin in ultrapure water (ThermoFisher, USA) for 5 minutes (TCC, coverslips) or 15 minutes (ZMW). After incubation, the neutravidin solution was removed and the measuring wells were washed out with 1 mL of TNM50-200 buffer (50 mM Tris(hydroxymethyl)aminomethane hydrochloride, 50 mM sodium chloride, 200 mM magnesium chloride, pH 8.0). Remaining buffer was removed and HJ in TN50 buffer (50 mM Tris(hydroxymethyl)aminomethane hydrochloride, 50 mM sodium chloride, pH 8.0) added and incubated until the coverage was sufficient (20-50 pM HJ, 5 min for TCC and coverslips; 2-20 nM HJ, 2-5 min for ZMWs). The measurement wells were washed with 1 mL of TNM50-200 buffer, removing unbound HJ. The measurement buffer consisted of TNM50-200 buffer with 1 mM Trolox (Sigma Aldrich, USA), 1.12% w/v glucose, 1 mg/mL glucose oxidase (Sigma Aldrich, USA) and 0.04 mg/ml catalase (Sigma Aldrich, USA) for triplet state quenching and oxygen scavenging_56 57_. The movie acquisitions were done at different laser powers, pulse schemes and time resolutions ranging from 10-50 ms, as indicated. The two cameras (i.e., FRET donor acceptor detection channels) were position calibrated using fluorescent microspheres (FluoSpheres, ThermoFisher). The movies were acquired with the Beacon software (Teledyne Photometrics, USA) and saved as split sub-movies of workable sizes.

### Data Analysis

Single molecule fluorescence trajectories were extracted from the TIF movies in Igor Pro (Wavemetrics, USA) using a previously developed software package (Hugel lab, Freiburg, Germany) and custom scripts. In short, the trajectories were concatenated from multiple submovies and corrected for background, and correction factors. All calibration data was measured using ALEX on coverslips, and corrected using stoichiometry vs FRET efficiency histograms, as described_58_. All ZMW data was measured using continuous excitation and corrected for background and donor-to-acceptor leakage. The HJ interconversion kinetics are unaffected by FRET corrections. The two rate constants per molecule were determined directly from Hidden Markov modelling using SMACKS_34 59_.

### Rate to temperature conversion

Calibration curves for on and off rates were obtained by fitting the Arrhenius plot (**Figure 1d**, **Fig. S1**), with the rate constant *k*, pre-exponential factor *A*, activation energy *E_a_*, universal gas constant *R*, and the absolute temperature *T*:

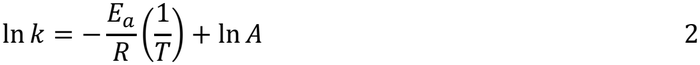

After per-molecule *k* to *T* conversion using these calibration curves (separate for on and off rates), all obtained *T* values were combined in one global temperature histogram, of which the global temperature was obtained by Gauss fitting (**Figure S7**). The Gaussian half-width at half-maximum (HWHM) provides the associated uncertainty measure (i.e. the y-error bars in **Figure 1-4**). The small x-error bars are given by the standard deviation *σ*_x_ of the measured laser power, which increased with increasing laser powers. The temperature vs. laser power reference plots were then fitted with a linear function to minimize the root-mean-square-orthogonal distance (RMSOD). The fit, with the number of datapoints *N*, slope *m*, y-intercept *c*, is weighted with the corresponding uncertainties *σ_x_*_,*i*_ and *σ_y_*_,*i*_ of each temperature value:

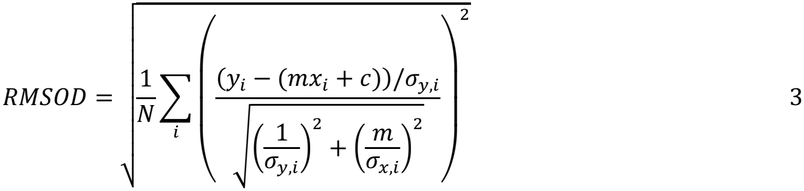

Absolute temperature increase values (in °C/[µW/µm^2^], e.g. **Fig. 2h**) were obtained from the temperature vs. laser power data (e.g. Fig. 2d,e,f) as the slope of a linear fit with y-intercept=0. Bootstrapping provided the mean slope and its standard error: N=10000 bootstrap replicates were randomly drawn with replacement. Dividing the mean slope with the laser power density gives the final value in °C/(µW/µm^2^), and its uncertainty was propagated accordingly. The main uncertainty contribution comes from the illuminated area.

### Duty cycle limit case models

Data obtained in **Figure 4d** was fitted with three different models for the T vs. duty cycle dependence, representing, (i) the rate-averaged limit case, (ii) the temperature-averaged limit case and (iii) the mixed model. The first limit case assumes that the molecule experiences *T*_100%_ during laser-on intervals and *T*_0%_ during laser-off intervals. Consequently, the molecule exhibits distinct kinetic rates during each interval: *k*_100%_ and *k*_0%_, respectively. The measured rates are thus time-averages of both rates weighted by the duty cycle *x*: *k_ave_* = *x* · *k*_100%_ + (1 − *x*) · *k*_0%_. This results in a logarithmic dependence *T_k_*__*ave*_(*x*) due to the Arrhenius relation between rates and temperatures:

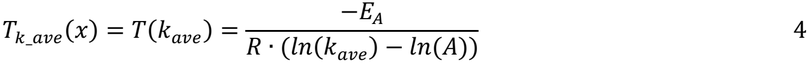

The second limit case assumes that the molecule experiences an average temperature during the pulsed excitation with duty cycle *x*, resulting in a linear *T_T_*__*ave*_(*x*) dependence:

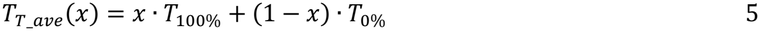

where *T*_100%_ is the temperature measured at continuous exposure and *T*_0%_ corresponds to room temperature, respectively.

Lastly, the mixed model combines both limit cases, using one free fit parameter, *a*, representing the contribution of each limit case to the fit. We estimate *a* = 0.45 based on the data shown in **Figure 4d**.

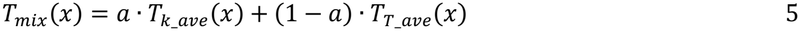

### Measurement of the HJ melting temperature

Melting curves were acquired by measuring the fluorescence over a temperature range of 25 – 95 °C (0.015 °C/s) of a 1:1 mix of Takyon® 2X MasterMix Blue dTTP (Eurogentec) and Holliday junction in TNM50-200 buffer using a qPCR thermocycler (QuantStudio 1, ThermoFisher). Takyon® 2X MasterMix Blue dTTP contains SYBR green, which can intercalate into dsDNA showing significantly more fluorescence when intercalated in dsDNA. Different concentrations of buffer and HJ were tested yielding similar melting temperatures (55.8 °C).

### Finite element simulations

Numerical simulations of the zero-mode waveguide (ZMW) system were performed using COMSOL Multiphysics 5.4 within a three-dimensional periodic domain. The simulation domain comprised a glass substrate, a thin metal layer with a nano-hole, and a water layer. It was modelled as a rectangular cuboid with periodic boundary conditions along the x- and y-directions (period: 1 µm, **cf. Figure S8**). Along the z-direction, the domain consisted of a 300 nm-thick glass substrate, a 100 nm-thick metal layer (5 nm Ti + 95 nm of specified metal), and a 1 µm-thick water layer, from bottom to top. The nano-hole in the metal layer had a diameter of 100 nm and was filled with water. Electromagnetic wave propagation and field distribution were governed by Maxwell’s equations, while heat absorption, dissipation, and the resulting temperature distribution were described by the heat conduction equation. The “*Electromagnetic Waves, Frequency Domain”* module (Maxwell’s equations) and the “*Heat Transfer in Solids”* module (heat conduction equation) were fully coupled in the simulation. The material parameters related to electromagnetic fields and thermal transport used in the simulations are listed in **Table 2**. In the electromagnetic wave module, a plane wave with the power density used in experiments was incident on the glass substrate from the bottom surface at an incidence angle of 70°, in the y-z plane, matching the experimental configuration. The wave’s polarization was set to s-polarization (electric field oscillating along the x-direction at the x-y plane) and p-polarization (electric field oscillating in the y-z plane), as indicated. In the heat transfer module, the top surface of the water layer was maintained at room temperature. Energy absorption from the incident light was modelled by considering both light intensity and the extinction coefficient. Additionally, an inward heat flux was applied at the bottom surface to account for heat absorbed by the thicker glass substrate beyond the simulation domain.

**Table 2:** Material parameters used in the simulation.

| *Material* | *Density<br>[kg/m<sup>3</sup>]* | *Thermal conductivity<br>[W/(m·K)]* | *Heat capacity<sup>†</sup><br>[J/(Kg·K)]* | *Refractive index<sup>‡</sup>* | *Extinction coefficient<sup>‡</sup>* | *Ref.* |
|---|---|---|---|---|---|---|
| *Glass* | 2510 | 1 | 850 | 1.52 | 2.4 × 10<sup>–5</sup> | <sup>60</sup> <sup>61</sup> |
| *Water* | 1000 | 0.594 | 4187 | 1.33 | 1.32 × 10<sup>–9</sup> | <sup>62</sup> <sup>61</sup> |
| *Pd* | 12000 | 71 | 195 | 1.57 | 3.68 | <sup>61</sup> <sup>63</sup> |
| *Al* | 2700 | 237 | 900 | 0.721 | 5.6 | <sup>61</sup> |
| *Au* | 19320 | 317 | 128 | 0.62 | 2.018 | <sup>61</sup> |
| *Ti* | 4500 | 11.4 | 523 | 2.44 | 3.3 | <sup>61</sup> |

<sup>†</sup> at constant pressure; <sup>‡</sup> at 532 nm.

## Supporting information

Supplementary Information Ghosh et al.

## Data and code availability statement

smFRET data is available at zenodo under doi: 10.5281/zenodo.25378341. The SMACKS code is available on github via doi: 10.5281/zenodo.5175389.

## Acknowledgements

We thank Pascal Lorentz for lending the external temperature controller and Sabine Huber for early experiments. S.S. acknowledges funding from the Swiss National Science Foundation as part of the NCCR Molecular Systems Engineering (51NF40–205608) and the University of Basel. C. W. acknowledges funding from Swedish Research Council (Vetenskapsrådet) under Grant 2025-05333, Göran Gustafsson Stiftelser in Sweden, and ÅForsk Foundation in Sweden under Grant 26-7.

## Notes

ZMW related work is under evaluation by University of Basel (as a potential owner) regarding potential intellectual property (IP) protection, attributed to B. Vermeer and S. Schmid. All other authors declare no competing interest.

## References

(1) Acuna, G. P.; Möller, F. M.; Holzmeister, P.; Beater, S.; Lalkens, B.; Tinnefeld, P. Fluorescence Enhancement at Docking Sites of DNA-Directed Self-Assembled Nanoantennas. Science 2012, 338 (6106), 506–510. DOI: doi:10.1126/science.1228638.

(2) Verardo, D.; Agnarsson, B. r.; Zhdanov, V. P.; Höök, F.; Linke, H. Single-Molecule Detection with Lightguiding Nanowires: Determination of Protein Concentration and Diffusivity in Supported Lipid Bilayers. Nano Letters 2019, 19 (9), 6182–6191. DOI: 10.1021/acs.nanolett.9b02226 (accessed 11/25/2026).

(3) Patra, S.; Claude, J.-B. t.; Wenger, J. r. m. Fluorescence Brightness, Photostability, and Energy Transfer Enhancement of Immobilized Single Molecules in Zero-Mode Waveguide Nanoapertures. ACS Photonics 2022, 9 (6), 2109–2118. DOI: 10.1021/acsphotonics.2c00349 (accessed 7/28/2026).

(4) Zhu, P.; Craighead, H. G. Zero-Mode Waveguides for Single-Molecule Analysis. Annual Review of Biophysics 2012, 41 (Volume 41, 2012), 269–293. DOI: 10.1146/annurev-biophys-050511-102338.

(5) Barulin, A.; Claude, J.-B. t.; Patra, S.; Bonod, N.; Wenger, J. r. m. Deep Ultraviolet Plasmonic Enhancement of Single Protein Autofluorescence in Zero-Mode Waveguides. Nano Letters 2019, 19 (10), 7434–7442. DOI: 10.1021/acs.nanolett.9b03137 (accessed 7/30/2026).

(6) Baaske, M. D.; Foreman, M. R.; Vollmer, F. Single-molecule nucleic acid interactions monitored on a label-free microcavity biosensor platform. Nature Nanotechnology 2014, 9 (11), 933–939. DOI: 10.1038/nnano.2014.180.

(7) Visser, E. W. A.; Horáček, M. j.; Zijlstra, P. Plasmon Rulers as a Probe for Real-Time Microsecond Conformational Dynamics of Single Molecules. Nano Letters 2018, 18 (12), 7927–7934. DOI: 10.1021/acs.nanolett.8b03860 (accessed 11/25/2026).

(8) Juan, M. L.; Gordon, R.; Pang, Y.; Eftekhari, F.; Quidant, R. Self-induced back-action optical trapping of dielectric nanoparticles. Nature Physics 2009, 5 (12), 915–919. DOI: 10.1038/nphys1422.

(9) Pang, Y.; Gordon, R. Optical Trapping of a Single Protein. Nano Letters 2012, 12 (1), 402–406. DOI: 10.1021/nl203719v (accessed 11/25/2026).

(10) Verschueren, D. V.; Pud, S.; Shi, X.; De Angelis, L.; Kuipers, L.; Dekker, C. Label-Free Optical Detection of DNA Translocations through Plasmonic Nanopores. ACS Nano 2018, 13 (1), 61–70. DOI: 10.1021/acsnano.8b06758 (accessed 7/30/2026).

(11) Shi, X.; Verschueren, D. V.; Dekker, C. Active Delivery of Single DNA Molecules into a Plasmonic Nanopore for Label-Free Optical Sensing. Nano Letters 2018, 18 (12), 8003–8010. DOI: 10.1021/acs.nanolett.8b04146 (accessed 11/25/2026).

(12) Levene, M. J.; Korlach, J.; Turner, S. W.; Foquet, M.; Craighead, H. G.; Webb, W. W. Zero-Mode Waveguides for Single-Molecule Analysis at High Concentrations. Science 2003, 299 (5607), 682–686. DOI: doi:10.1126/science.1079700.

(13) Reed, B. D.; Meyer, M. J.; Abramzon, V.; Ad, O.; Ad, O.; Adcock, P.; Ahmad, F. R.; Alppay, G.; Ball, J. A.; Beach, J.;, et al. Real-time dynamic single-molecule protein sequencing on an integrated semiconductor device. Science 2022, 378 (6616), 186–192. DOI: doi:10.1126/science.abo7651.

(14) Baffou, G. Thermoplasmonics: Heating Metal Nanoparticles Using Light; Cambridge University Press, 2017. DOI: 10.1017/9781108289801.

(15) Wang, Y.; Chen, G.; Chaker, M.; Ma, D. Plasmonic photothermal nanomaterials for solar steam generation. Chemical Science 2025, 16 (36), 16483–16510. DOI: 10.1039/d5sc03309h (accessed 7/28/2026).

(16) Qin, Z.; Bischof, J. C. Thermophysical and biological responses of gold nanoparticle laser heating. Chemical Society Reviews 2012, 41 (3), 1191–1217. DOI: 10.1039/c1cs15184c (accessed 11/25/2026).

(17) Baffou, G.; Kreuzer, M. P.; Kulzer, F.; Quidant, R. Temperature mapping near plasmonic nanostructures using fluorescence polarization anisotropy. Opt. Express 2009, 17 (5), 3291–3298. DOI: 10.1364/OE.17.003291.

(18) Nooteboom, S. W.; Wang, Y.; Dey, S.; Zijlstra, P. Real-Time Interfacial Nanothermometry Using DNA-PAINT Microscopy. Small 2022, 18 (31), 2201602. DOI: 10.1002/smll.202201602 (accessed 2026/11/25).

(19) Herzog, J. B.; Knight, M. W.; Natelson, D. Thermoplasmonics: Quantifying Plasmonic Heating in Single Nanowires. Nano Letters 2014, 14 (2), 499–503. DOI: 10.1021/nl403510u (accessed 7/28/2026).

(20) Jiang, Q.; Rogez, B. t.; Claude, J.-B. t.; Baffou, G.; Wenger, J. r. m. Temperature Measurement in Plasmonic Nanoapertures Used for Optical Trapping. ACS Photonics 2019, 6 (7), 1763–1773. DOI: 10.1021/acsphotonics.9b00519 (accessed 7/28/2026).

(21) Klughammer, N.; Dekker, C. Palladium zero-mode waveguides for optical single-molecule detection with nanopores. Nanotechnology 2021, 32 (18), 18LT01. DOI: 10.1088/1361-6528/abd976.

(22) Yang, S.; Klughammer, N.; Barth, A.; Tanenbaum, M. E.; Dekker, C. Zero-Mode Waveguide Nanowells for Single-Molecule Detection in Living Cells. ACS Nano 2023, 17 (20), 20179–20193. DOI: 10.1021/acsnano.3c05959.

(23) Goldschen-Ohm, M. P.; White, D. S.; Klenchin, V. A.; Chanda, B.; Goldsmith, R. H. Observing Single-Molecule Dynamics at Millimolar Concentrations. Angew. Chem. 2017, 129 (9), 2439–2442. DOI: 10.1002/ange.201612050.

(24) Samiee, K. T.; Moran-Mirabal, J. M.; Cheung, Y. K.; Craighead, H. G. Zero Mode Waveguides for Single-Molecule Spectroscopy on Lipid Membranes. Biophysical Journal 2006, 90 (9), 3288–3299. DOI: 10.1529/biophysj.105.072819.

(25) Vermeer, B.; Shin, D. H.; Vogel, A.; Zundel, F.; Caneva, S.; Schmid, S. Nanophotonic DyeCycling delivers single-molecule FRET beyond photobleaching to identify heterogenous dynamics in DNA and protein systems. bioRxiv 2026, 2026.2009.2023.753919. DOI: 10.64898/2026.09.23.753919.

(26) Edel, J. B.; Wu, M.; Baird, B.; Craighead, H. G. High Spatial Resolution Observation of Single-Molecule Dynamics in Living Cell Membranes. Biophysical Journal 2005, 88 (6), L43–L45. DOI: 10.1529/biophysj.105.061937 (accessed 2026/07/28).

(27) Richards, C. I.; Luong, K.; Srinivasan, R.; Turner, S. W.; Dougherty, D. A.; Korlach, J.; Lester, H. A. Live-Cell Imaging of Single Receptor Composition Using Zero-Mode Waveguide Nanostructures. Nano Letters 2012, 12 (7), 3690–3694. DOI: 10.1021/nl301480h (accessed 7/30/2026).

(28) Fore, S.; Yuen, Y.; Hesselink, L.; Huser, T. Pulsed-Interleaved Excitation FRET Measurements on Single Duplex DNA Molecules Inside C-Shaped Nanoapertures. Nano Letters 2007, 7 (6), 1749–1756. DOI: 10.1021/nl070822v (accessed 7/28/2026).

(29) Baibakov, M.; Patra, S.; Claude, J.-B.; Moreau, A.; Lumeau, J.; Wenger, J. Extending Single-Molecule Förster Resonance Energy Transfer (FRET) Range beyond 10 Nanometers in Zero-Mode Waveguides. ACS Nano 2019, 13 (7), 8469–8480. DOI: 10.1021/acsnano.9b04378.

(30) Baek, S.; Han, D.; Kwon, S.-R.; Sundaresan, V.; Bohn, P. W. Electrochemical Zero-Mode Waveguide Potential-Dependent Fluorescence of Glutathione Reductase at Single-Molecule Occupancy. Analytical Chemistry 2022, 94 (9), 3970–3977. DOI: 10.1021/acs.analchem.1c05091 (accessed 7/28/2026).

(31) Chizhik, A. I.; Rother, J.; Gregor, I.; Janshoff, A.; Enderlein, J. Metal-induced energy transfer for live cell nanoscopy. Nature Photonics 2014, 8 (2), 124–127. DOI: 10.1038/nphoton.2013.345.

(32) Laidler, K. J. Unconventional applications of the Arrhenius law. Journal of Chemical Education 1972, 49 (5), 343–343. DOI: 10.1021/ed049p343 (accessed 9/24/2026).

(33) McKinney, S. A.; Déclais, A.-C.; Lilley, D. M. J.; Ha, T. Structural dynamics of individual Holliday junctions. Nature Structural Biology 2003, 10 (2), 93–97. DOI: 10.1038/nsb883.

(34) Schmid, S.; Götz, M.; Hugel, T. Single-Molecule Analysis beyond Dwell Times: Demonstration and Assessment in and out of Equilibrium. Biophysical Journal 2016, 111 (7), 1375–1384. DOI: 10.1016/j.bpj.2016.08.023 (accessed 2026/04/20).

(35) Hohng, S.; Wilson, T. J.; Tan, E.; Clegg, R. M.; Lilley, D. M. J.; Ha, T. Conformational Flexibility of Four-way Junctions in RNA. Journal of Molecular Biology 2004, 336 (1), 69–79. DOI: 10.1016/j.jmb.2003.12.014.

(36) Overmars, F. J. J.; Altona, C. NMR study of the exchange rate between two stacked conformers of a model holliday junction11Edited by I. Tinoco. Journal of Molecular Biology 1997, 273 (3), 519–524. DOI: 10.1006/jmbi.1997.1340.

(37) Lakowicz, J. R. Radiative decay engineering 5: metal-enhanced fluorescence and plasmon emission. Analytical Biochemistry 2005, 337 (2), 171–194. DOI: 10.1016/j.ab.2004.11.026.

(38) Baffou, G.; Quidant, R. Thermo-plasmonics: using metallic nanostructures as nano-sources of heat. Laser & Photonics Reviews 2013, 7 (2), 171–187. DOI: 10.1002/lpor.201200003.

(39) Martin, W. E.; Srijanto, B. R.; Collier, C. P.; Vosch, T.; Richards, C. I. A Comparison of Single-Molecule Emission in Aluminum and Gold Zero-Mode Waveguides. The Journal of Physical Chemistry A 2016, 120 (34), 6719–6727. DOI: 10.1021/acs.jpca.6b03309 (accessed 7/28/2026).

(40) Ghenuche, P.; de Torres, J.; Moparthi, S. B.; Grigoriev, V.; Wenger, J. r. m. Nanophotonic Enhancement of the Förster Resonance Energy-Transfer Rate with Single Nanoapertures. Nano Letters 2014, 14 (8), 4707–4714. DOI: 10.1021/nl5018145 (accessed 7/28/2026).

(41) Baibakov, M.; Barulin, A.; Roy, P.; Claude, J.-B.; Patra, S.; Wenger, J. Zero-mode waveguides can be made better: fluorescence enhancement with rectangular aluminum nanoapertures from the visible to the deep ultraviolet. Nanoscale Advances 2020, 2 (9), 4153–4160, 10.1039/D0NA00366B. DOI: 10.1039/D0NA00366B.

(42) Chen, J.; Petrov, A.; Tsai, A.; O’Leary, S. E.; Puglisi, J. D. Coordinated conformational and compositional dynamics drive ribosome translocation. Nature Structural & Molecular Biology 2013, 20 (6), 718–727. DOI: 10.1038/nsmb.2567.

(43) Korlach, J.; Marks, P. J.; Cicero, R. L.; Gray, J. J.; Murphy, D. L.; Roitman, D. B.; Pham, T. T.; Otto, G. A.; Foquet, M.; Turner, S. W. Selective aluminum passivation for targeted immobilization of single DNA polymerase molecules in zero-mode waveguide nanostructures. Proc. Natl. Acad. Sci. 2008, 105 (4), 1176–1181. DOI: 10.1073/pnas.0710982105 (accessed 2025/10/01).

(44) Rakić, A. D. Algorithm for the determination of intrinsic optical constants of metal films: application to aluminum. Appl. Opt. 1995, 34 (22), 4755–4767. DOI: 10.1364/AO.34.004755.

(45) Al Masud, A.; Martin, W. E.; Moonschi, F. H.; Park, S. M.; Srijanto, B. R.; Graham, K. R.; Collier, C. P.; Richards, C. I. Mixed metal zero-mode guides (ZMWs) for tunable fluorescence enhancement. Nanoscale Advances 2020, 2 (5), 1894–1903. DOI: 10.1039/c9na00641a (accessed 7/30/2026).

(46) Jiang, Q.; Rogez, B.; Claude, J.-B.; Moreau, A.; Lumeau, J.; Baffou, G.; Wenger, J. Adhesion layer influence on controlling the local temperature in plasmonic gold nanoholes. Nanoscale 2020, 12 (4), 2524–2531. DOI: 10.1039/c9nr08113e (accessed 7/30/2026).

(47) Ma, H.; Tian, P.; Pello, J.; Bendix, P. M.; Oddershede, L. B. Heat Generation by Irradiated Complex Composite Nanostructures. Nano Letters 2014, 14 (2), 612–619. DOI: 10.1021/nl403798j (accessed 7/28/2026).

(48) Hecht, E.; Education, P.; Lippert, K. Optik; De Gruyter, 2023.

(49) Enoch, S.; Bonod, N. Plasmonics: From Basics to Advanced Topics; Springer Berlin Heidelberg, 2012.

(50) Jauffred, L.; Samadi, A.; Klingberg, H.; Bendix, P. M.; Oddershede, L. B. Plasmonic Heating of Nanostructures. Chemical Reviews 2019, 119 (13), 8087–8130. DOI: 10.1021/acs.chemrev.8b00738 (accessed 7/28/2026).

(51) Brongersma, M. L.; Halas, N. J.; Nordlander, P. Plasmon-induced hot carrier science and technology. Nature Nanotechnology 2015, 10 (1), 25–34. DOI: 10.1038/nnano.2014.311.

(52) Holmstrom, Erik D.; Dupuis, Nicholas F.; Nesbitt, David J. Pulsed IR Heating Studies of Single-Molecule DNA Duplex Dissociation Kinetics and Thermodynamics. Biophysical Journal 2014, 106 (1), 220–231. DOI: 10.1016/j.bpj.2013.11.008.

(53) Patra, S.; Baibakov, M.; Claude, J.-B.; Wenger, J. Surface passivation of zero-mode waveguide nanostructures: benchmarking protocols and fluorescent labels. Scientific Reports 2020, 10 (1), 5235. DOI: 10.1038/s41598-020-61856-9.

(54) Chandradoss, S. D.; Haagsma, A. C.; Lee, Y. K.; Hwang, J.-H.; Nam, J.-M.; Joo, C. Surface Passivation for Single-molecule Protein Studies. JoVE 2014, (86), e50549. DOI: doi:10.3791/50549.

(55) Hübner, C. G.; Renn, A.; Renge, I.; Wild, U. P. Direct observation of the triplet lifetime quenching of single dye molecules by molecular oxygen. The Journal of Chemical Physics 2001, 115 (21), 9619–9622. DOI: 10.1063/1.1421382 (accessed 9/23/2026).

(56) Cordes, T.; Vogelsang, J.; Tinnefeld, P. On the Mechanism of Trolox as Antiblinking and Antibleaching Reagent. Journal of the American Chemical Society 2009, 131 (14), 5018–5019. DOI: 10.1021/ja809117z.

(57) Benesch, R. E.; Benesch, R. Enzymatic Removal of Oxygen for Polarography and Related Methods. Science 1953, 118 (3068), 447–448. DOI: doi:10.1126/science.118.3068.447.

(58) Hellenkamp, B.; Schmid, S.; Doroshenko, O.; Opanasyuk, O.; Kühnemuth, R.; Rezaei Adariani, S.; Ambrose, B.; Aznauryan, M.; Barth, A.; Birkedal, V.;, et al. Precision and accuracy of single-molecule FRET measurements—a multi-laboratory benchmark study. Nature Methods 2018, 15 (9), 669–676. DOI: 10.1038/s41592-018-0085-0.

(59) SMACKS. 10.5281/zenodo.5175389.

(60) SCHOTT AG, D 263® M Designed for use as microscopy cover glass Datasheet. https://www.schott.com/en-gb/products/d-263-p1000318 (accessed).

(61) Material Library of COMSOL Multiphysics 5.4.0.

(62) Polyanskiy, M. N. Refractiveindex.info database of optical constants. Scientific Data 2024, 11 (1), 94. DOI: 10.1038/s41597-023-02898-2.

(63) Johnson, P. B.; Christy, R. W. Optical constants of transition metals: Ti, V, Cr, Mn, Fe, Co, Ni, and Pd. Physical Review B 1974, 9 (12), 5056–5070. DOI: 10.1103/PhysRevB.9.5056.

