## Supplementary Information Ghosh et al. for "FRET-Based Nano-Thermometry Quantifies Laser-Induced Heating in Nanophotonic Structures"

* Correspondence: sonja.schmid@unibas.ch

### Table of Contents



| | |
|---|---|
| Figure S1 | Arrhenius-based calibration curves for rate-to-temperature conversion and their kinetic and thermodynamic analysis. |
| Figure S2 | FRET efficiency histograms from coverslips and ZMWs. |
| Figure S3 | No heating is observed on coverslip for increasing laser powers. |
| Figure S4 | Consistent rate distributions are found across experimental conditions. |
| Figure S5 | Gaussian fitting procedure and comparison of temperatures obtained from on- and off-rates. |
| Figure S6 | Melting temperature of the HJ construct. |
| Figure S7 | Global temperature resolution estimation by cross-validation against independent data. |
| Figure S8 | Simulated spatial distribution of the electric field intensity and temperature around the Pd-ZMW under s-polarized excitation. |
| Figure S9 | Simulated distribution of the electric field intensity and temperature around Pd-, Au-, and Al-ZMW, under s-polarized excitation. |
| Figure S10 | Simulated distribution of the electric field intensity and temperature around Pd-ZMW, comparing s- vs. p-polarized excitation. |
| Figure S11 | Single-molecule fluorescent intensity comparison between p- and s-polarization at different laser powers. |
| Figure S12 | Representative traces and FRET histograms using p-polarized light in ZMWs. |
| Figure S13 | On coverslips, only room temperature values are measured under s- and p-polarization. |
| Figure S14 | Screening the effective time resolution of the Arrhenius-based temperature readout. |
| Figure S15 | Shifting the acquisition interval within the excitation interval has no effect on temperatures. |
| Figure S16 | Measuring the illuminated area by Gaussian fitting of the photobleached intensity profile. |

### SI figures

**a**

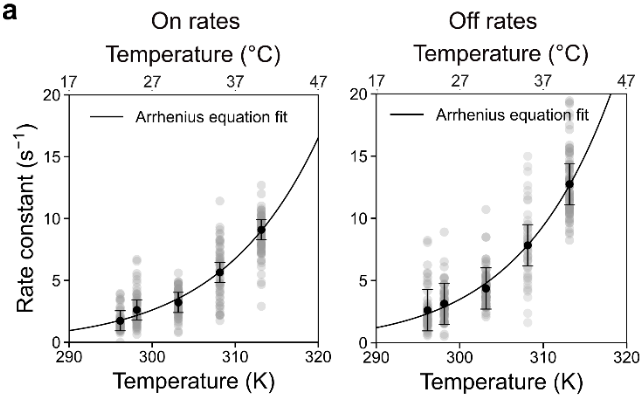


**b**

| | Activation energy ($E_a$) | Pre-exponential factor (A) |
|---|---|---|
| On rate | 73.2 ± 7.1 kJ/mol | 1.4E13 ± 7.8E13 $s^{-1}$ |
| Off rate | 75.5 ± 4.3 kJ/mol | 4.9E13 ± 3.7E13 $s^{-1}$ |

**c**

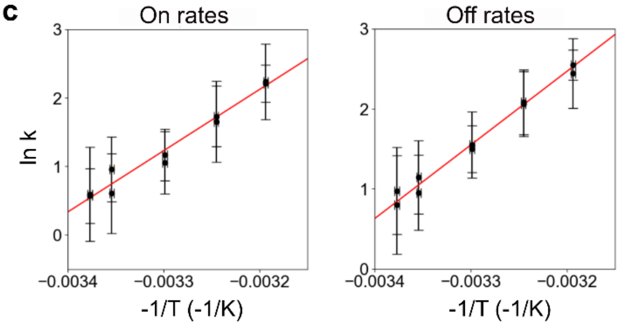


**d**

| | Activation energy ($E_a$) | Pre-exponential factor (ln A) (ln ($s^{-1}$)) |
|---|---|---|
| On rate | 74.3 ± 4.1 kJ/mol | 30.7 ± 1.6 |
| Off rate | 76.4 ± 2.5 kJ/mol | 31.9 ± 1.0 |

**e**

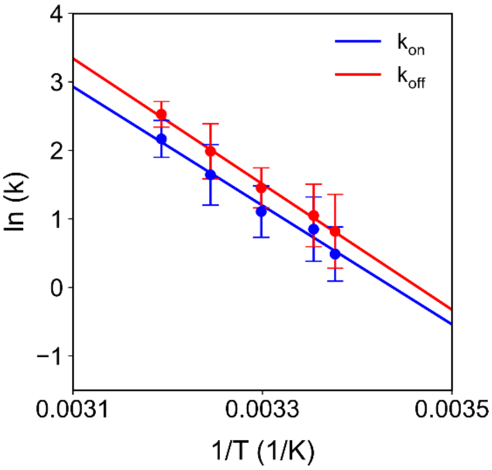


**f**

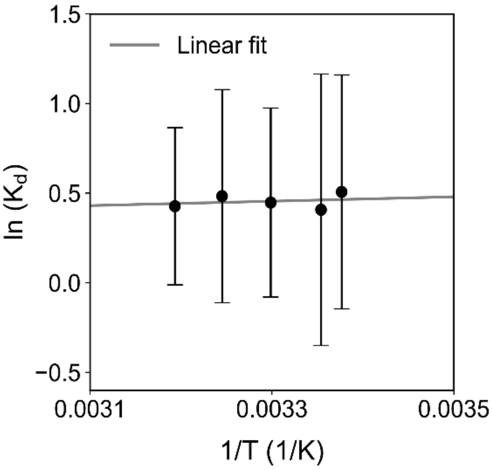


***Figure S1: Arrhenius-based calibration curves for rate-to-temperature conversion and their kinetic and thermodynamic analysis. (a)*** *On and off rates show an exponential dependence with temperature.* ***(b)*** *The fitted parameters of (a) using the Arrhenius equation.* ***(c)*** *Linearized Arrhenius plot for on and off rates showing the fit of the Arrhenius equation. Temperatures in the main text were converted using this linearized Arrhenius plot.* ***(d)*** *The fitted parameters from (c).* ***(e)*** *Linearized Arrhenius plot showing the on (blue) and off rates (red). The circles show the mean value and the error bars show ±standard deviation.* ***(f)*** *Van’t Hoff plot of the HJ dynamics based on the calibration curve in (a). The circles show the mean* $ln(K_d)$ *with* $K_d = k_{off}/k_{on}$ *and the error bars represent the propagated standard deviation of* $ln(K_d)$ *obtained from replicate measurements.*

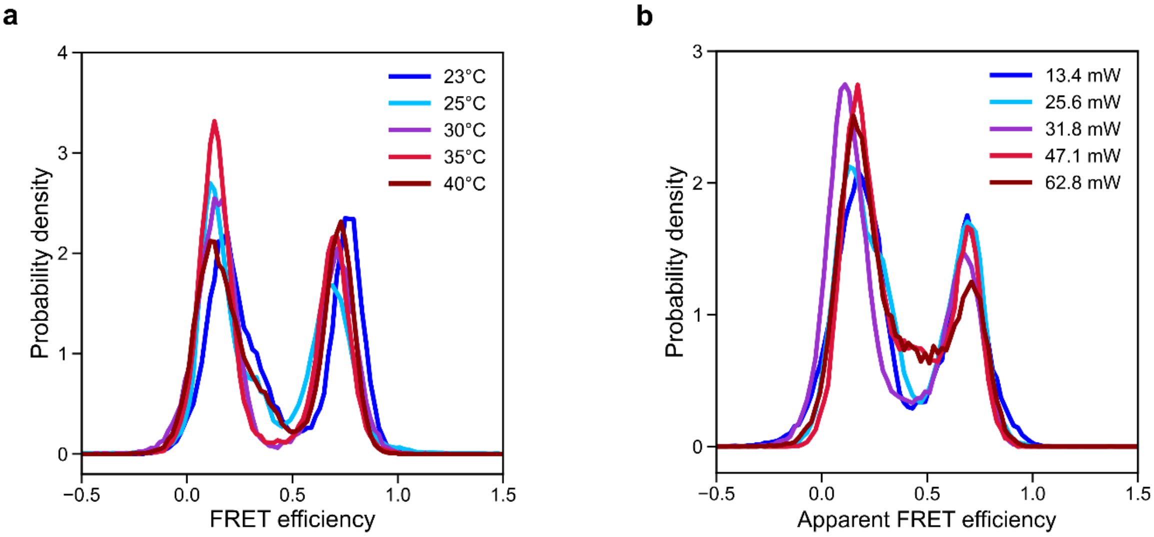


***Figure S2: FRET efficiency histograms from coverslips and ZMW. (a)*** *Area-normalized FRET efficiency histograms measured on coverslips at varied temperatures (ALEX-derived and fully corrected).* ***(b)*** *Area-normalized apparent FRET efficiency histograms measured in Pd-ZMW with varied laser powers. These apparent FRET efficiencies were measured using continuous, s-polarized excitations and corrected for background and donor-to-acceptor leakage. All histograms were fitted with a double-Gaussian function to determine the two populations. The fitted mean FRET efficiencies and corresponding standard deviations (Gaussian widths, $\sigma$) of the two populations are $0.14 \pm 0.10$ and $0.72 \pm 0.09$ for the coverslip, and $0.16 \pm 0.12$ and $0.67 \pm 0.10$ for the ZMW measurements, respectively.*

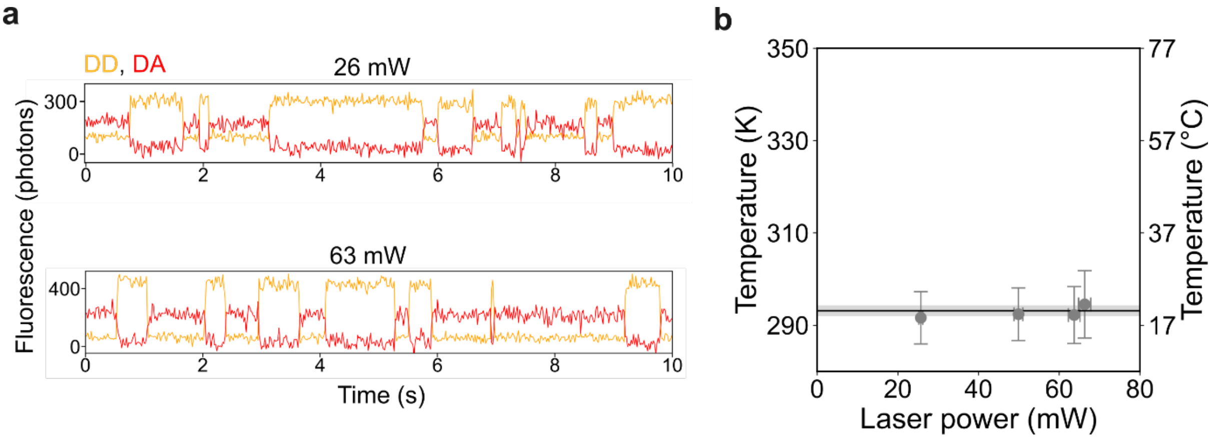


***Figure S3: No heating is observed on coverslip for increasing laser powers. (a)*** *Representative HJ smFRET trajectories measured on coverslips at the indicated laser powers.* ***(b)*** *On coverslips, only room temperature values are found (293.15 K, black line), independent of the laser powers used. The Gaussian mean temperatures ± HWHM are shown. This control experiment proves that laser induced heating is unique to the ZMWs.*

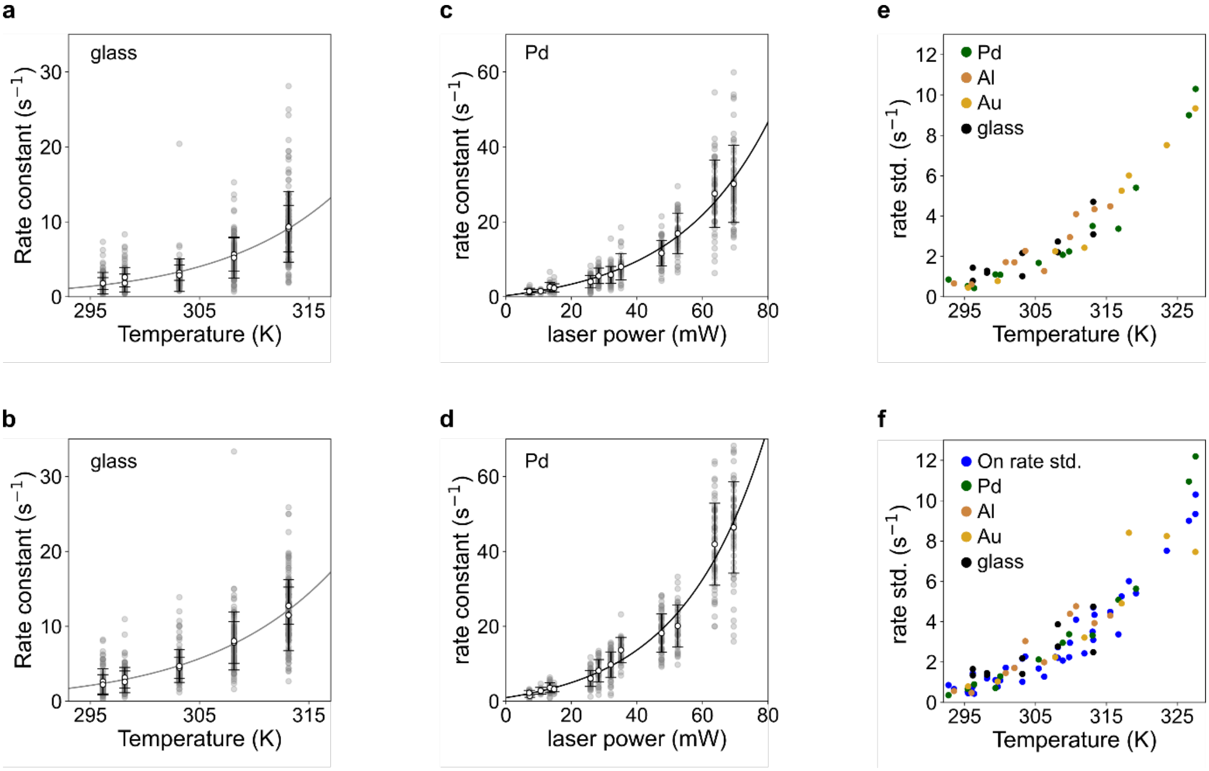


***Figure S4: Consistent rate distributions are found across experimental conditions. (a)*** *On rates extracted from single HJ molecules measured on a coverslip at different temperatures (gray datapoints) with corresponding mean values (white) and standard deviations (black error bars). Higher temperatures result in higher standard deviations.* ***(b)*** *Equivalent of (a) for off rates. Total number of molecules: 740.* ***(c)*** *Equivalent of (a) measured inside Pd-ZMW at different laser powers. Higher laser powers result in higher standard deviations.* ***(d)*** *Equivalent of (c) for off rates. Total number of molecules: 483.* ***(e)*** *HJ on rate standard deviations (std.) from the indicated measurements plotted against the set temperature for single-molecules measured on glass (black) and against the measured temperature for single molecules measured in ZMWs (Pd – green, Al – brown, Au – gold). The rate distributions (std.) are consistent across different substrates and increase consistently with temperature, confirming independence of the rate distributions from the used material.* ***(f)*** *Equivalent of (e) for the off rates, including the on rates distribution from (e) for comparison (blue). Comparable distributions are found for on and off rates.*

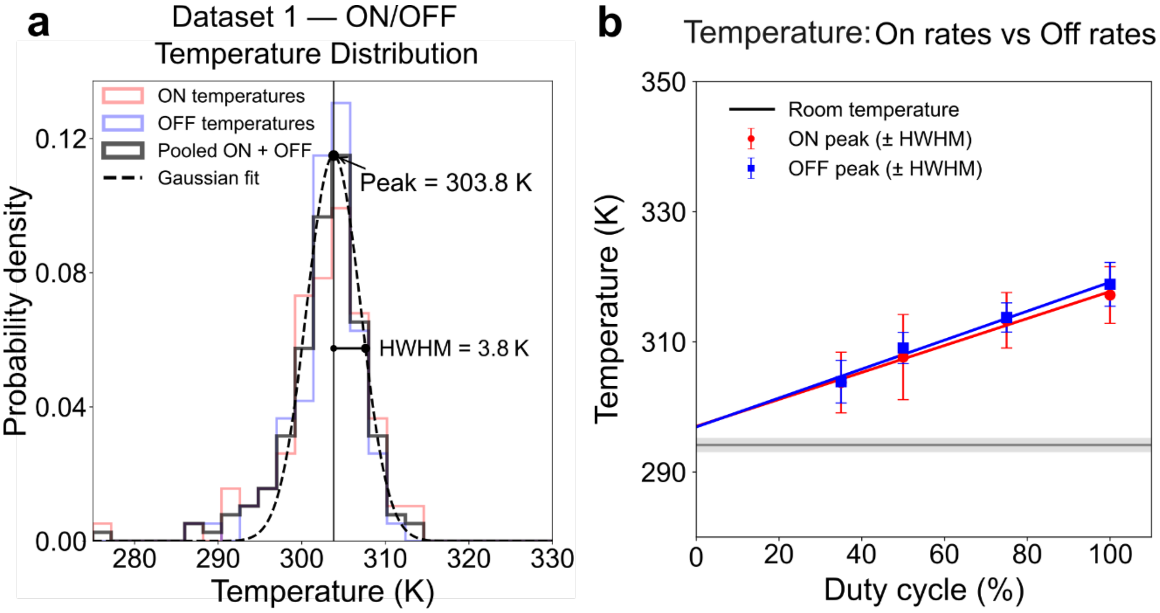


***Figure S5: Gaussian fitting procedure and comparison of temperatures obtained from on and off rates. (a)*** *Temperature values obtained from converting kinetic rates from single molecules are compiled in a histogram. Three area-normalized histograms are shown for on rates (faint red), off rates (faint blue), combined (black). The center of a Gaussian fit (dashed black line) gives the representative temperature of the distribution (303.8 K in this example). The half-width at half-maximum (HWHM; 3.8 K in this example) defines the y-error bar in each direction.* ***(b)*** *Consistent temperatures are derived from on and off rates, here shown using the example of the duty cycle experiments under pulsed excitation (main text Figure 4). The Gaussian means of temperature histograms (cf. panel a) and ± HWHM are shown for on and off rates. The black horizontal line indicates Room temperature (293.15 K).*

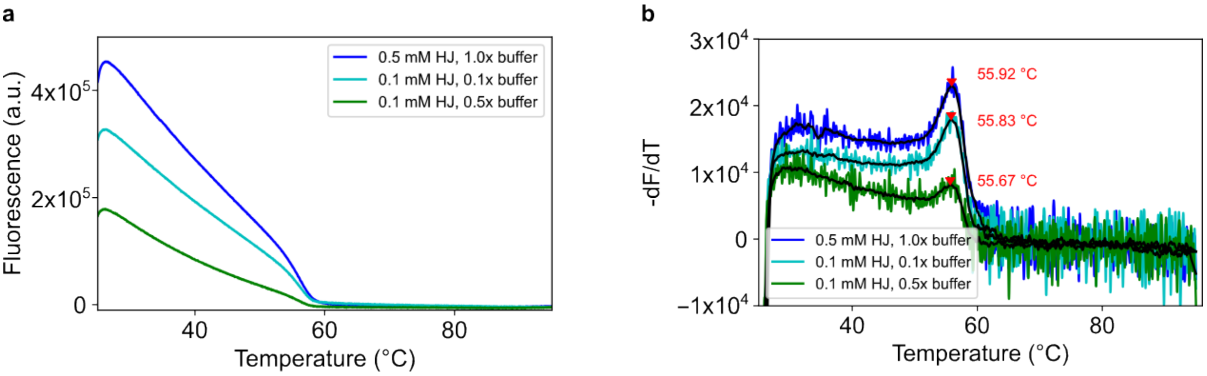


***Figure S6: Melting temperature of the HJ construct.*** *Melting curves of the HJ indicate a melting temperature of 56 °C (55.81 ± 0.13 °C) consistent across the indicated buffer conditions. 1x buffer was 50 mM Tris, 50 mM NaCl, 200 mM $MgCl_2$ (TNM50-200). See Methods for details.* ***(a)*** *Fluorescence of the HJ construct with an intercalating dye measured with increasing temperature (0.015 °C/ s), at indicated concentrations. Only double stranded DNA leads to a fluorescent signal, while single stranded DNA shows no fluorescence. With increasing temperature, the fluorescence reduces to zero, indicating the dissociation of the HJ into single stranded DNA (melting).* ***(b)*** *Derivative of the melting curve in a). Melting temperatures, where 50% of the HJ are dissociated, appear as peaks which were analyzed with a peak finding algorithm and are depicted in red. Different concentrations of the TNM50-200 buffer were screened and showed no salt dependence of the melting temperature for the used buffers. The melting temperature of the HJ used here was estimated as the average of all three measurements giving 56 °C (55.81 ± 0.13 °C).*

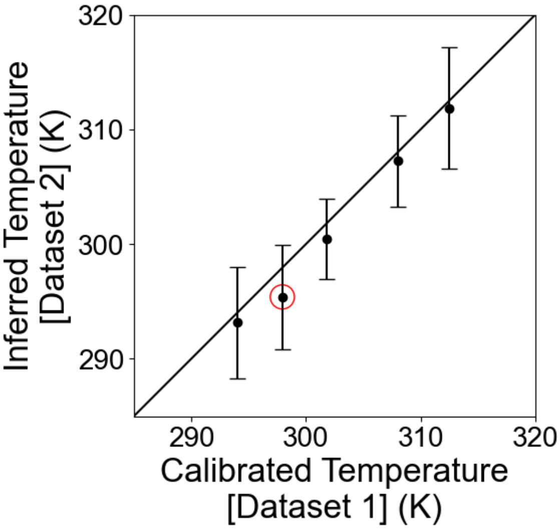


***Figure S7: Global temperature resolution estimation by cross-validation against independent data.*** *The reproducibility between two datasets, Dataset 1 and Dataset 2 measured one year apart, is shown. First, calibration curves (for on and off rates) were generated using Dataset 1. Rates obtained from the independently acquired Dataset 2 were then converted into temperatures using the calibration curves from Dataset 1 and plotted against the temperatures derived from Dataset 1. The diagonal would represent identical temperatures from cross-validation. The root-mean-square-orthogonal distance (RMSOD), quantifying the deviation from identity, was calculated for each datapoint. Encircled in red is the datapoint with the maximum RMSOD (1.78) defining the global resolution of the temperature readout. Error bars represent the Gaussian widths of the temperature histograms used for temperature estimation from Dataset 2 (cf. Figure S5).*

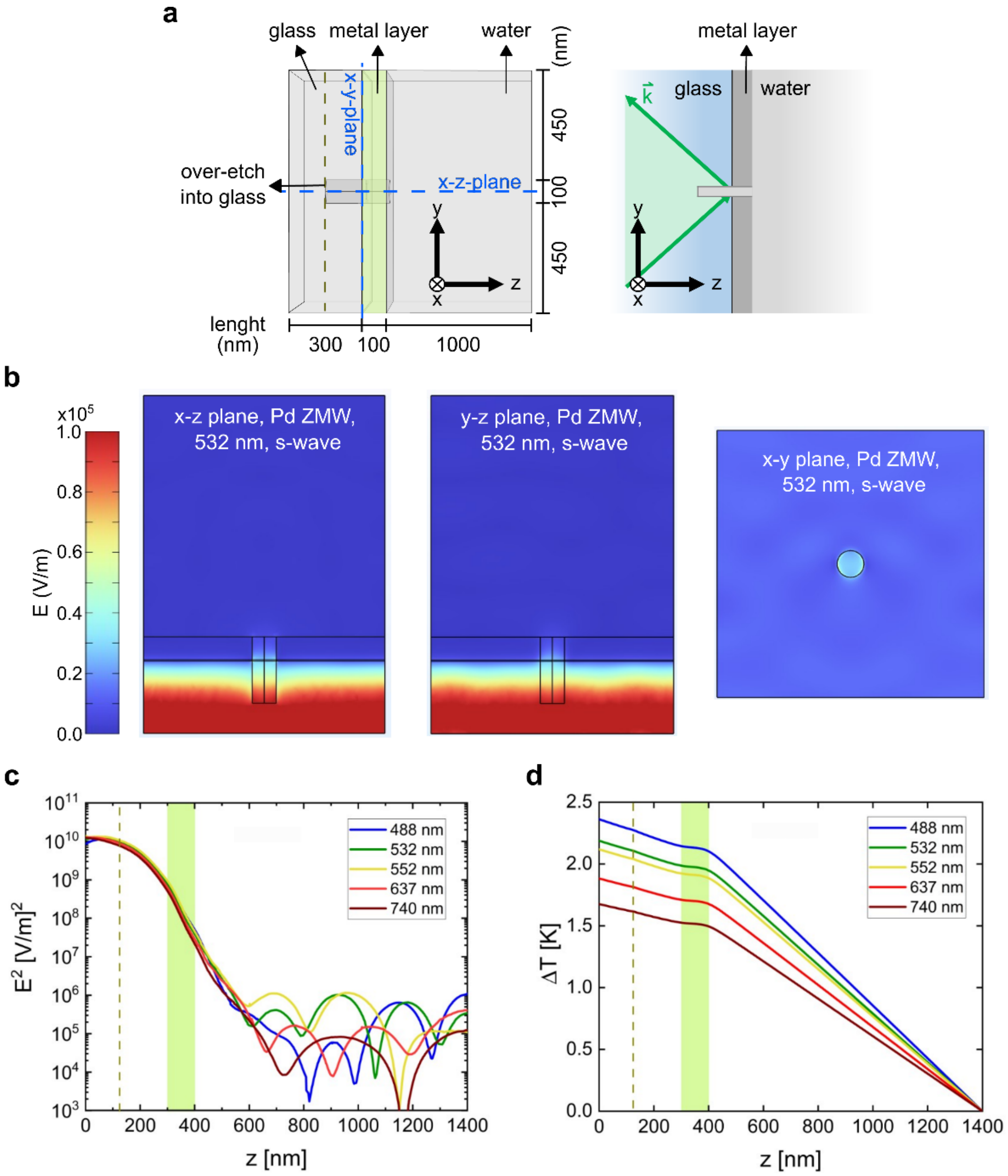


***Figure S8: Simulated spatial distribution of the electric field and temperature around the Pd-ZMW under s-polarized excitation. (a)*** *Schematic of the simulated dimensions described in the main text (left), and (right) illustration of the inclined excitation and k-vector. The x-z (blue dashed line) and y-z (shown here) planes are symmetrical planes through the vertical central axis of the ZMW, while the x-y (blue dashed line) plane is located at the glass-metal interface.* ***(b)*** *The electric field obtained by finite elements simulations for the three planes (indicated in a), displayed using the heat map on the left.* ***(c)*** *The electric field intensity (i.e. magnitude squared) decays exponentially along the central axis through a ZMW for varied excitation wavelengths. The metal layer is highlighted in green.* ***(d)*** *The simulated temperature rise $\Delta T$ resulting from the light-matter interaction, plotted along the central axis through a ZMW for varied excitation wavelengths. The metal layer is highlighted in green. Note that simulated absolute temperatures are systematically underestimated by the reduced simulation domain (see main text), but the quantitative trends, relative values, and distributions remain reliable.*

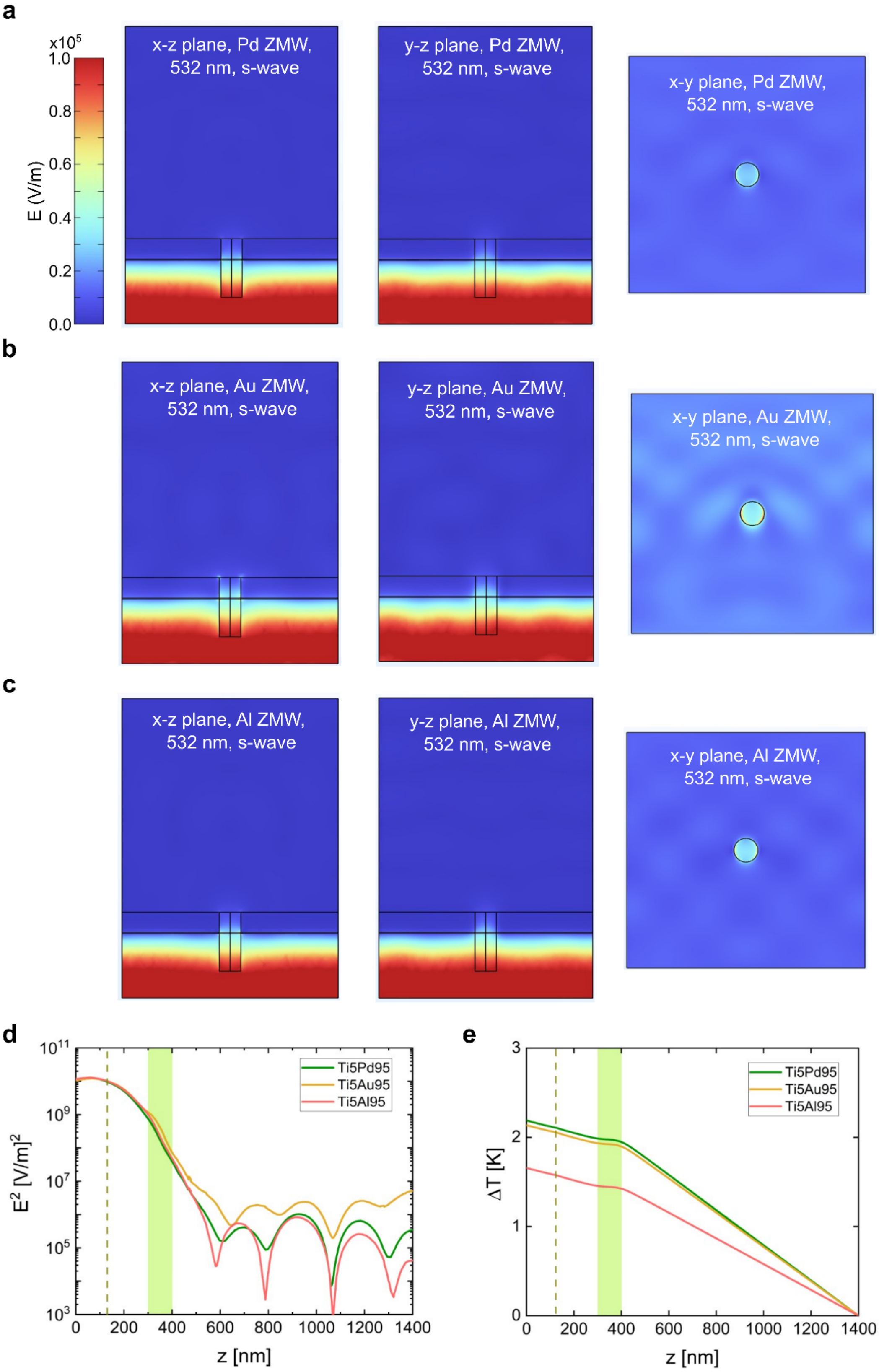


***Figure S9: Simulated distribution of the electric field and temperature around Pd-, Au-, and Al-ZMW, under s-polarized excitation. (a-c)*** *The electric field obtained by finite elements simulations for the three planes (indicated in Fig. S8a), displayed using the heat map on the left of panel (a).* ***(a)***

*Simulation for Pd-ZMWs; **(b)** for Au-ZMWs; **(c)** for Al-ZMWs. **(d)** The electric field intensity (i.e. magnitude squared) decays exponentially along the central axis through a ZMW, displayed for varied metals including the 5 nm titanium adhesion layer (see Methods). The metal layer is highlighted in green. **(e)** The simulated temperature rise $\Delta T$ resulting from the light-matter interaction, plotted along the central axis through a ZMW for varied metals (as in d). Note that simulated absolute temperatures are systematically underestimated by the reduced simulation domain (see main text), but the quantitative trends, relative values, and distributions remain reliable. The electric field and temperature distributions depend strongly on the chosen metal. Coinciding with experimental observation, Pd and Au give a similar temperature increase, which is much higher than that caused by Al.*

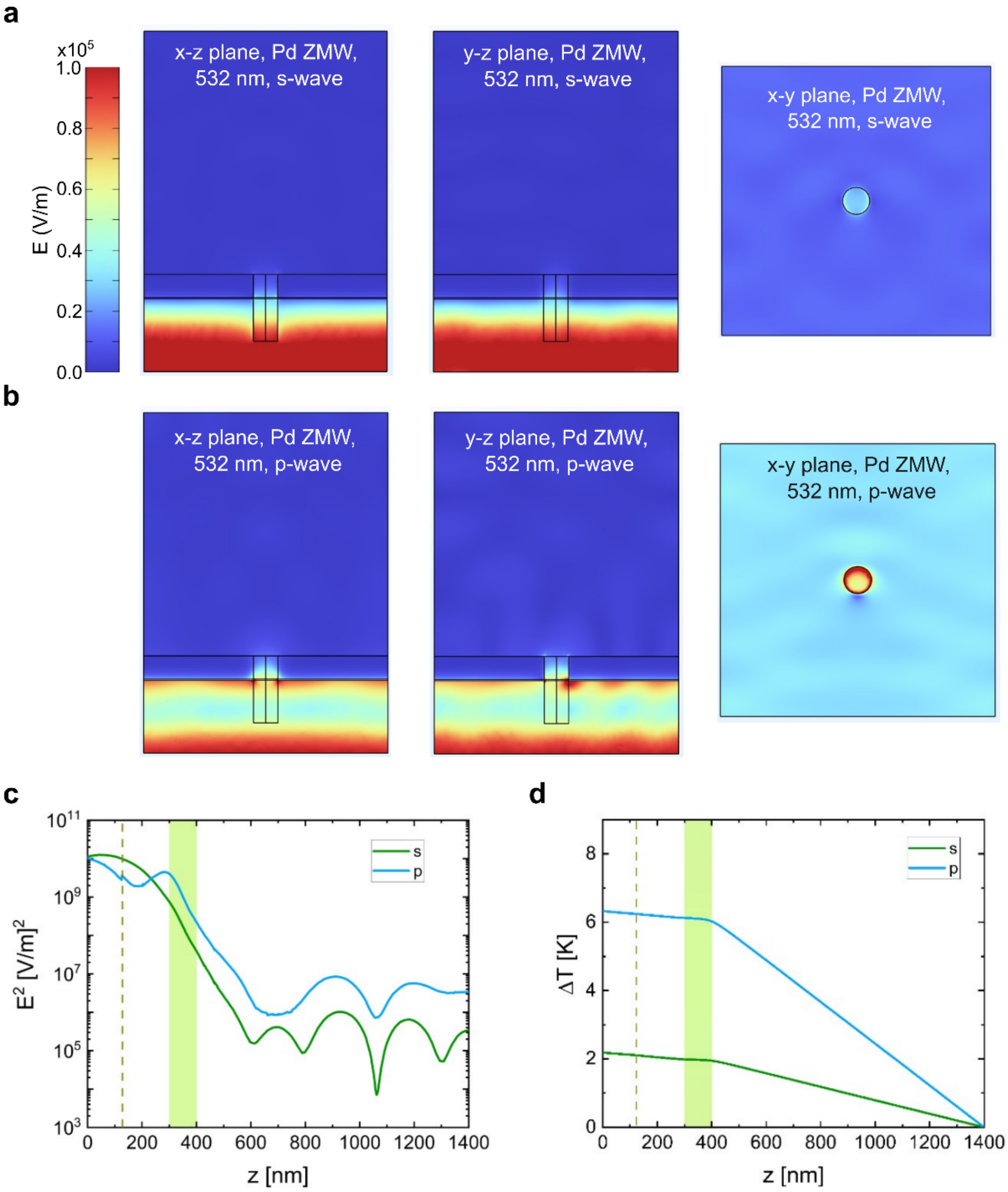


***Figure S10: Simulated distribution of the electric field and temperature around Pd-ZMW, comparing s- vs. p-polarized excitation. (a,b)*** *The electric field obtained by finite elements simulations for the three planes (indicated in Fig. S8a), displayed using the heat map on the left of panel a.* ***(a)*** *Simulation for s-polarized excitation;* ***(b)*** *for p-polarized excitation.* ***(c)*** *The electric field intensity (i.e. magnitude squared) decays exponentially along the central axis through a ZMW and differs for s- and p-polarization. The metal layer is highlighted in green.* ***(d)*** *The simulated temperature rise $\Delta T$ resulting from s- and p-polarized excitation, plotted along the central axis through a ZMW. The metal layer is highlighted in green. Note that simulated absolute temperatures are systematically underestimated by the reduced simulation domain (see main text), but the quantitative trends, relative values, and distributions remain reliable. P-polarization (i.e., electrical field polarized in the y-z plane) generates a much higher temperature increase than s-polarization (i.e., electrical field polarized in the x-y plane), in agreement with our experimental results.*

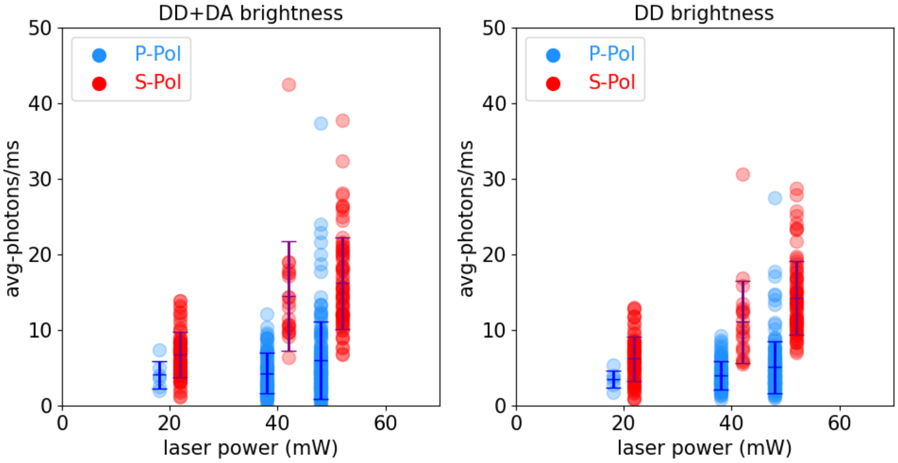


***Figure S11: Single-molecule fluorescent intensity comparison between p- and s-polarization at different laser powers.*** *Datapoints obtained under p-polarization (13.9 mW, 26.9 mW, 33.3 mW) show a lower averaged intensity than under s-polarization (13.5 mW, 26.0 mW, 32.2 mW) for similar laser powers. Only molecules showing a single donor and acceptor bleaching step were considered (number range of molecules p-pol: 6-145; s-pol: 60-79).*

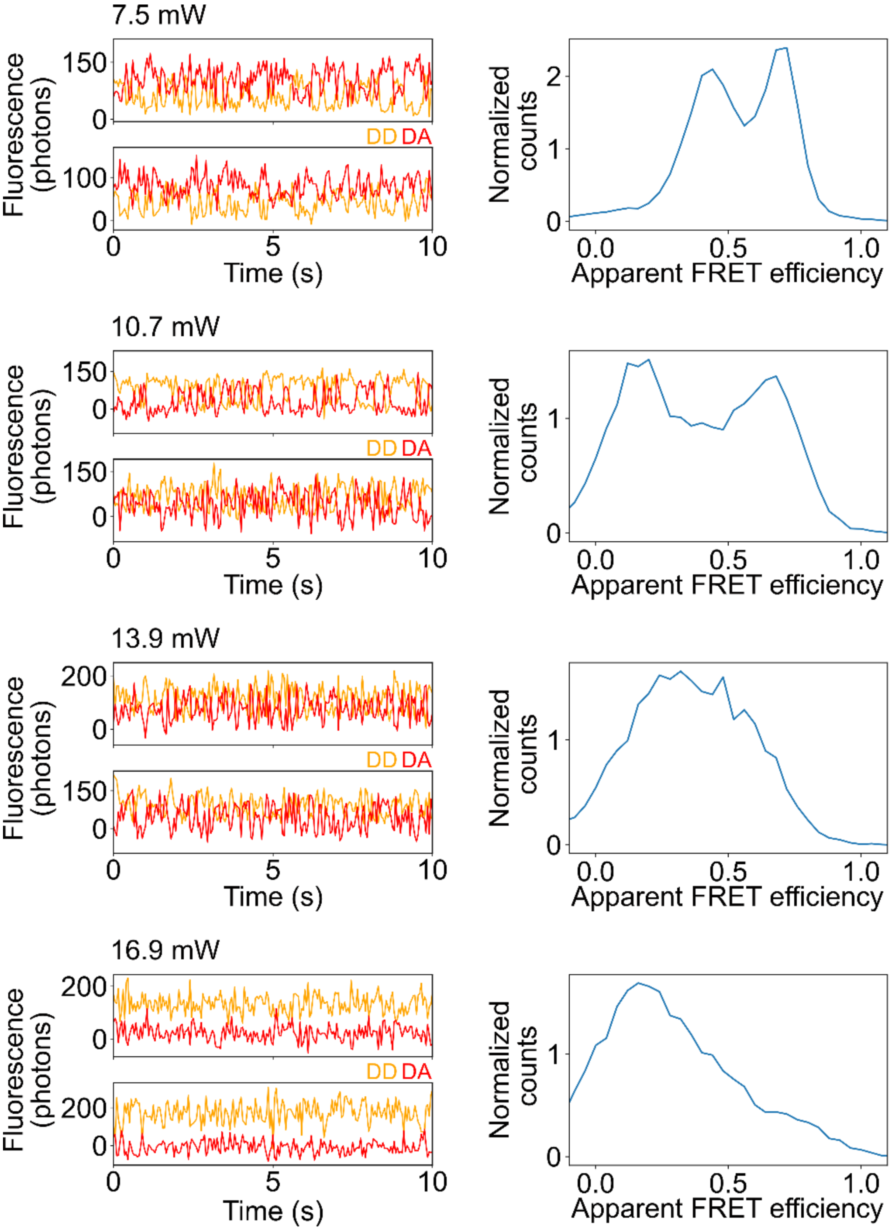


***Figure S12: Representative traces and apparent FRET histograms using p-polarized light in ZMWs.*** *Measurements were performed with continuous green illumination with a 50 ms framerate. Histograms at 13.9 mW and 16.9 mW do not show two populations (High FRET and Low FRET) and were not considered for the linear fit in Figure 3.*

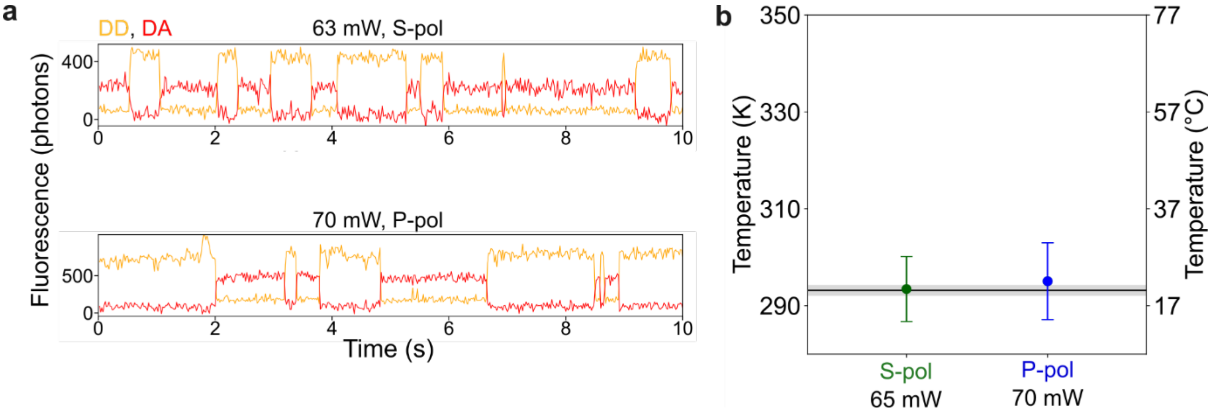


***Figure S13: On coverslips, only room temperature values are measured under s- and p-polarization. (a)*** *Representative HJ smFRET trajectories using conventional glass coverslips using s- and p-polarized laser at the similar power of 532 nm laser.* ***(b)*** *The temperatures obtained with s- and p-polarization using glass coverslip remain constant with values close to the room temperature (293.15 K, black line). The circles indicate the central position of the Gaussian peak obtained from the on and the off rates and the vertical error bars correspond to the ±HWHM of the fitted Gaussian distributions.*

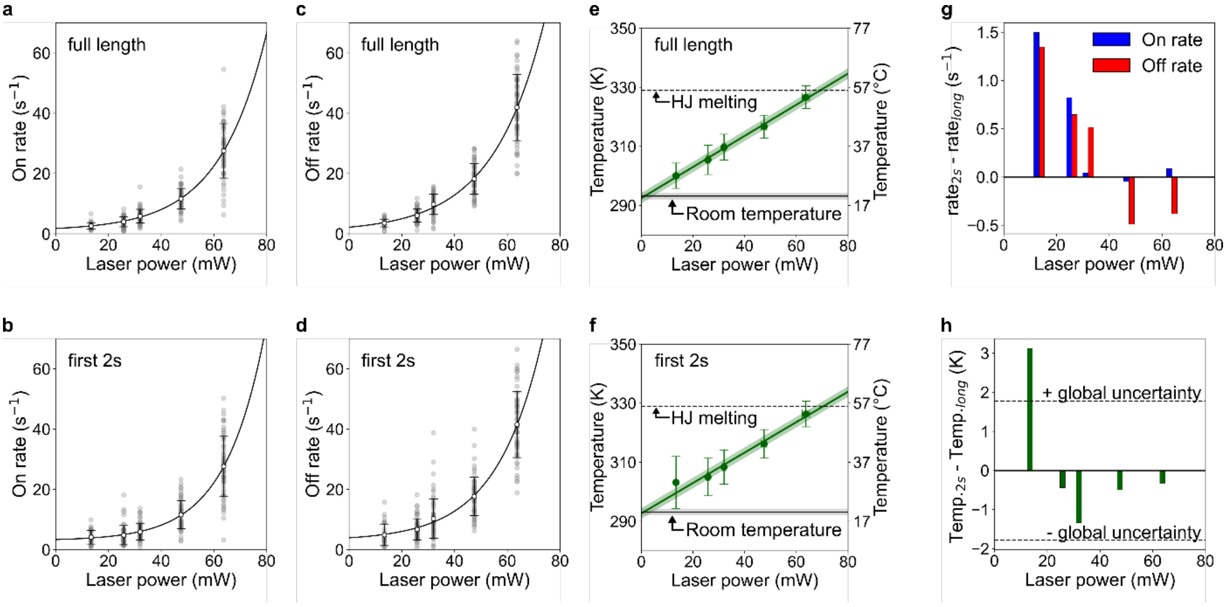


***Figure S14: Screening the effective time resolution of the Arrhenius-based temperature readout.*** ***(a, b)*** *HJ on rates measured at different laser powers in Pd-ZMW, each grey dot indicates the extracted rate from an individual molecule. White dots show the average rate per condition with error bars indicating the standard deviation. In (a), the full single molecule trajectory was used for rate extraction using SMACKS-based Hidden Markov modelling (HMM); in (b) only the first 2 s of each single molecule trajectory was used for rate extraction.* ***(c, d)*** *Same as in a and b but for the off rates.* ***(e, f)*** *ZMW temperature as a function of 532 nm laser power estimated from the full length of the trajectory in (e) and estimated using only the first 2 s of each trajectory in (f). Green points represent the Gaussian mean temperatures ± HWHM (cf. Figure S5).* ***(g)*** *Comparison of the rate differences between first 2 s and full-length analysis as a function of laser power. For lower laser powers, slightly higher rates are extracted, when using only the first two seconds of every trajectory.* ***(h)*** *Comparison of the temperature differences between the first 2 s and the full-length analysis at various laser powers. For powers ≥ 26.0 mW (≥ 37 °C), the difference in estimated temperatures is lower than the global temperature uncertainty of 1.8 °C (cf. Figure S7), showing that temperatures can be determined within an effective time resolution of < 2 s. With small laser powers ≤ 14.7 mW (≤ 26 °C), 2 s become insufficient to estimate temperatures accurately (too low number of HJ transitions to estimate accurate rates), which can be seen as the temperature difference between the two analysis exceeds the global temperature uncertainty. Total number of molecules: 268.*

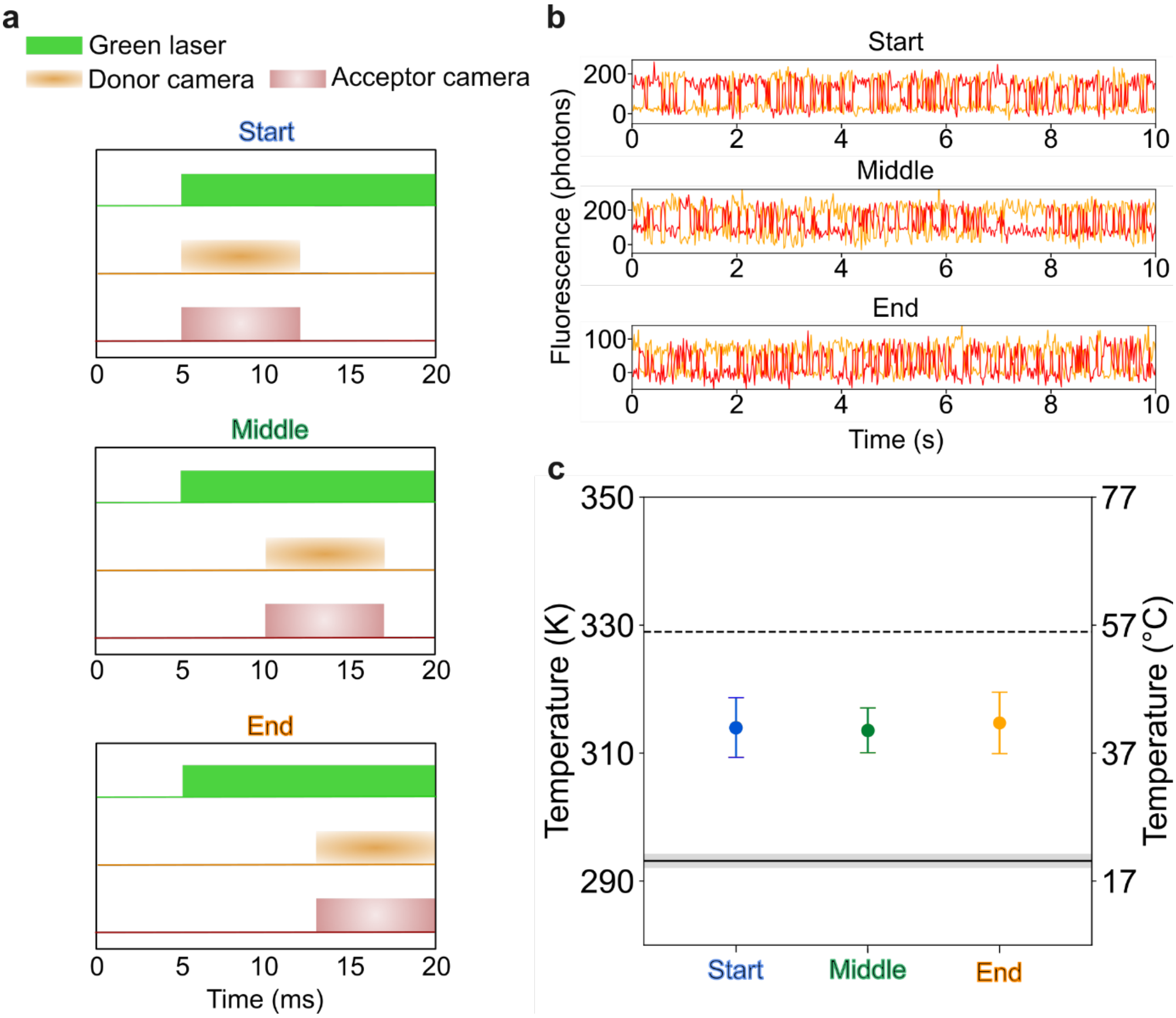


***Figure S15: Shifting the acquisition interval within the excitation interval has no effect on temperatures. (a)*** *Schematic of three pulsed acquisition schemes, with the acquisition interval at the beginning (top), middle (center), or the end (bottom) of the green excitation interval. In all three cases, the laser pulse is 75% of the time resolution (20 ms) and the laser power is 47 mW.* ***(b)*** *Representative single-molecule FRET trajectories with donor emission after donor excitation (orange) and FRET-sensitized acceptor emission after donor excitation (red).* ***(c)*** *The temperatures obtained with the acquisition interval at the start, middle and end of the 75% excitation interval remain near constant. The solid black horizontal line indicates room temperature (293.15 K), while the dashed black line indicates the HJ melting temperature. The circles are the Gaussian mean temperatures ± HWHM (cf. Figure S5).*

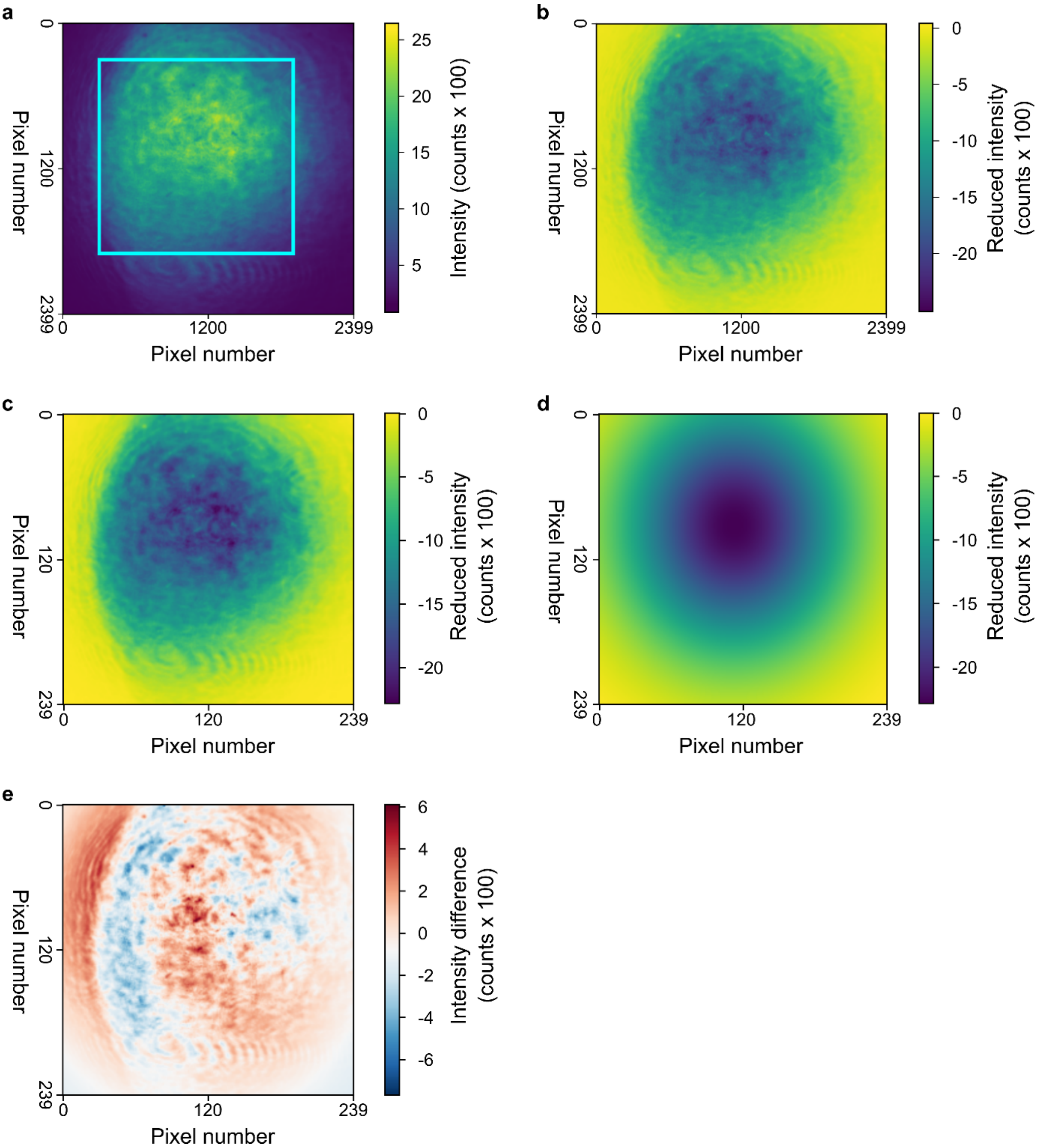


***Figure S16: Measuring the illuminated area by Gaussian fitting of the photobleached intensity profile. (a)*** *The laser profile is shown by the fluorescence intensity of a coverslip fully covered with Cy3b fluorophores, measured over the full detector chip. The normal field of view used for smFRET measurements is indicated in cyan. Depicted is the first frame of a 1 min measurement (1 acquisition / second, 1 ms exposure time, 7.2 mW laser power), background corrected from a measurement without Cy3b.* ***(b)*** *Photobleaching after 1 min laser exposure shows a comparable laser profile to (a).* ***(c)*** *Image in (b) binned through averaging for 10x data reduction, used for gaussian fitting.* ***(d)*** *2D-Gaussian fit to the data in (c) using Equation 1 (Methods). The resulting gaussian is slightly elliptical in y-direction.* ***(e)*** *Intensity difference between the data (c) and the fit (d), showing the Gaussian fit describes the data well.*
